# FragSift: Learning from Quantum-Scored Fragments Enables Efficient Molecular Screening

**DOI:** 10.64898/2026.12.10.772846

**Authors:** Saltuk Mustafa Eyrilmez, Jakub Kopko, Stanislav Mazurenko, Jiri Sedlar, Jiri Damborsky, Josef Sivic, David Bednar

## Abstract

Screening large molecular libraries requires identifying promising compounds before applying expensive physical calculations. Machine-learning models can accelerate this selection, but often rely on limited experimental binding-affinity data. Here we dock and relax fragments containing at most 13 heavy atoms into each target’s binding site. We train target-specific graph neural networks contrastively using semi-empirical quantum-mechanical (SQM) scores of favorable and unfavorable configurations. These models generalize to ranking larger, drug-sized molecules. Across six retrospective DEKOIS 2.0 targets, our FragSift model forwards 3% of each library to SQM rescoring, reducing this dominant computational cost 33-fold. Selecting the six highest-ranked candidates per target (36 in total) recovers 23 known active compounds, compared with 24 after full-library SQM rescoring. On its own, the learned model places an active among the top six for every target, including one where docking and molecular-mechanics scoring place none. Together, target-specific physical supervision and transfer across molecular size enable efficient screening without experimental binding-affinity labels.

## Introduction

Identifying molecules that bind to a protein of interest is a central task in drug discovery. Structure-based virtual screening uses the protein’s three-dimensional structure to rank candidates from chemical libraries spanning up to billions of compounds^1,2^. Detailed physical calculations are too expensive to apply to every candidate. Screening pipelines therefore typically begin with faster methods, such as molecular docking (which predicts how compounds fit into the protein’s binding site) or learned surrogate filtering. More expensive calculations are then applied to progressively smaller subsets^3^. Compounds discarded early cannot be recovered at later stages. The challenge is to retain promising candidates while concentrating the computational budget on a small fraction of the library.

Semi-empirical quantum-mechanical (SQM) scoring evaluates how favorably a compound interacts with a target protein^4^ (Fig. 1a). By treating the complex at the electronic-structure level, SQM captures environment-dependent polarization, charge transfer, and directional non-covalent interactions that empirical docking functions and fixed-charge molecular-mechanics (MM) force fields cannot represent explicitly^5,6^. Previous studies have demonstrated its ability to identify active compounds across structurally diverse protein targets^6,7^. However, its computational cost limits its use to selected subsets of a library. Cheaper MM calculations can refine predicted binding geometries and help select compounds for SQM evaluation, but their ranking performance varies across targets. The key limitation is therefore the selection step: compounds that SQM would rank highly may be discarded by the preceding MM filter.

**Figure 1.**
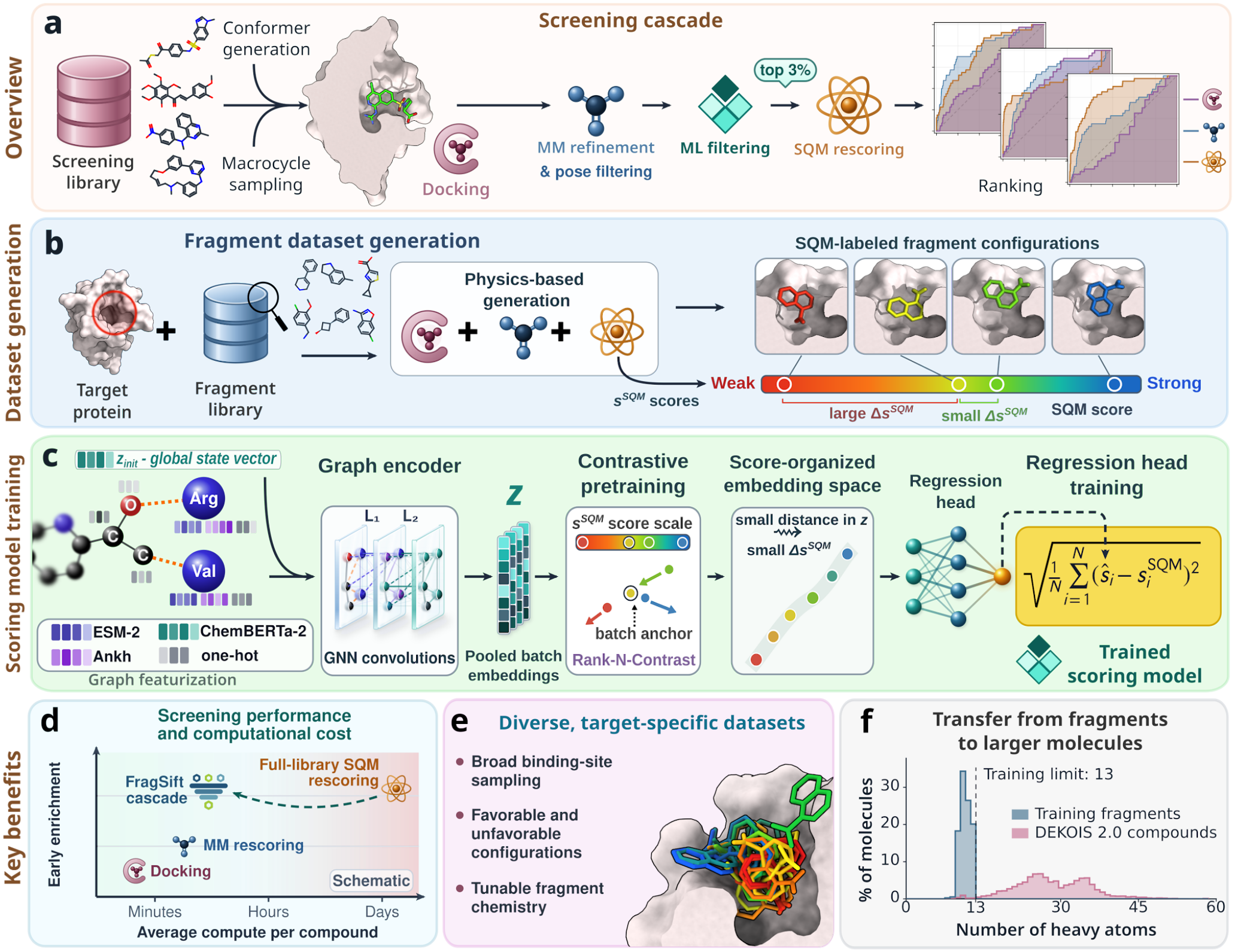
Target-specific virtual screening with FragSift trained on quantum-scored fragments. (a) Screening cascade. After conformer generation and docking, molecular-mechanics (MM) refinement and pose filtering retain configurations for each compound. FragSift-CL then performs machine-learning (ML) filtering to select a compound shortlist (top 3%). Semi-empirical quantum-mechanical (SQM) rescoring of the shortlisted compounds produces the final ranking. (b) Fragment dataset generation. Fragments are docked into each target’s binding site, relaxed with MM and assigned an SQM score for each retained pose. Colors indicate weak to strong binding, as estimated by SQM scoring. Brackets mark examples of small and large score differences, and matching colors identify the corresponding poses in c. (c) Scoring model training. A graph encoder combines features of ligand atoms and interacting protein residues, together with a molecule-level ChemBERTa-2 embedding of the ligand (z_init_) that initializes the global graph state, into one embedding per pose (z). For each anchor pose, contrastive pretraining favors higher embedding similarity for poses with smaller absolute SQM-score differences from the anchor. The encoder weights are then frozen and a regression head is trained to predict SQM scores. (d) Screening performance and computational cost. The schematic illustrates how the FragSift cascade reduces average compute per compound while retaining much of the early enrichment achieved by full-library SQM rescoring. The time axis is illustrative. (e) Diverse, target-specific datasets. Fragment docking samples favorable and unfavorable placements across the pocket. Fragment chemistry can be tailored to each target, and SQM supplies training labels without experimental affinity measurements. (f) Transfer from fragments to larger molecules. Heavy-atom distributions illustrate the transfer evaluated here, from training fragments with at most 13 heavy atoms to predominantly larger DEKOIS 2.0 benchmark compounds.

A broadly transferable machine-learning scoring function could support compound selection across many protein targets^8,9,10^. Such models are often trained on experimental binding affinities, which measure how strongly compounds bind to proteins. Datasets such as PDBbind^11^ cover a limited range of targets, and both their protein–compound structures and affinity measurements carry uncertainty. They predominantly represent observed binders, providing little direct supervision on compounds that do not bind to a given protein. Benchmarking studies have reported reduced generalization on held-out test sets and protein targets that differ substantially from those represented during training^9,12,13,14,15^. Augmenting the data with predicted binding geometries expands the available structural examples but can still rely on the original experimental affinity labels^16^. Such augmentation leaves the supervision dependent on the coverage and quality of those measurements. When benchmarks suffer from chemical bias or overlap between training and test sets in ligands^17,18^ or proteins, evaluation results can also overestimate performance on unfamiliar targets^9,13,14,19,20,21^.

For a screening campaign focused on a particular protein, a practical alternative is to generate training examples and their labels computationally and train a model specifically for that target. The resulting model can be reused across screens of the same protein. Small fragments offer a tractable way to sample local interactions within a protein binding site^22^. Their value as training data depends on whether the learned information transfers to larger molecules, where chemical groups occur together in many different combinations.

Here we introduce FragSift, a framework for target-specific molecular screening with three contributions. First, whereas previous target-specific approaches relied on molecular-mechanics simulations^23^ or classical fragment-mapping grids^24,25^, we develop a computational method to dock, relax, and score single-pharmacophore fragments^26^ (Enamine catalog) at the SQM level, providing datasets for six protein targets (Fig. 1b,e). These datasets span favorable and unfavorable configurations within each binding site, providing physical supervision without experimental affinity labels or known binders. Second, we train target-specific graph neural networks^9^ on these SQM-labeled fragments using either direct regression (FragSift-Reg) or a contrastive ranking objective^27^ (FragSift-CL) (Fig. 1c). Models fitted to fragments containing at most 13 non-hydrogen (heavy) atoms (Fig. 1f) generalize to ranking larger, drug-sized molecules (Fig. 2). We analyze protein–molecule contacts and find that small random sets of these fragments collectively reproduce many of the contacts formed by larger molecules (Fig. 3). Under contrastive training, neighboring configurations in the learned representation have more similar SQM scores than under direct regression (Supplementary Figs. S2–S4), improving mean early enrichment across six retrospective DEKOIS 2.0^28^ targets. Third, we deploy FragSift-CL as a machine-learning (ML) filter between MM refinement and final SQM rescoring in our virtual screening cascade (Fig. 1a). Across the six targets, rescoring 3% of each library recovers 23 known active compounds among the six highest-ranked candidates per target (36 in total), compared with 24 after full-library SQM rescoring (Fig. 4a). This reduces the number of compounds requiring final SQM rescoring, and thus the dominant computational cost, approximately 33-fold (Fig. 1d).

**Figure 2.**
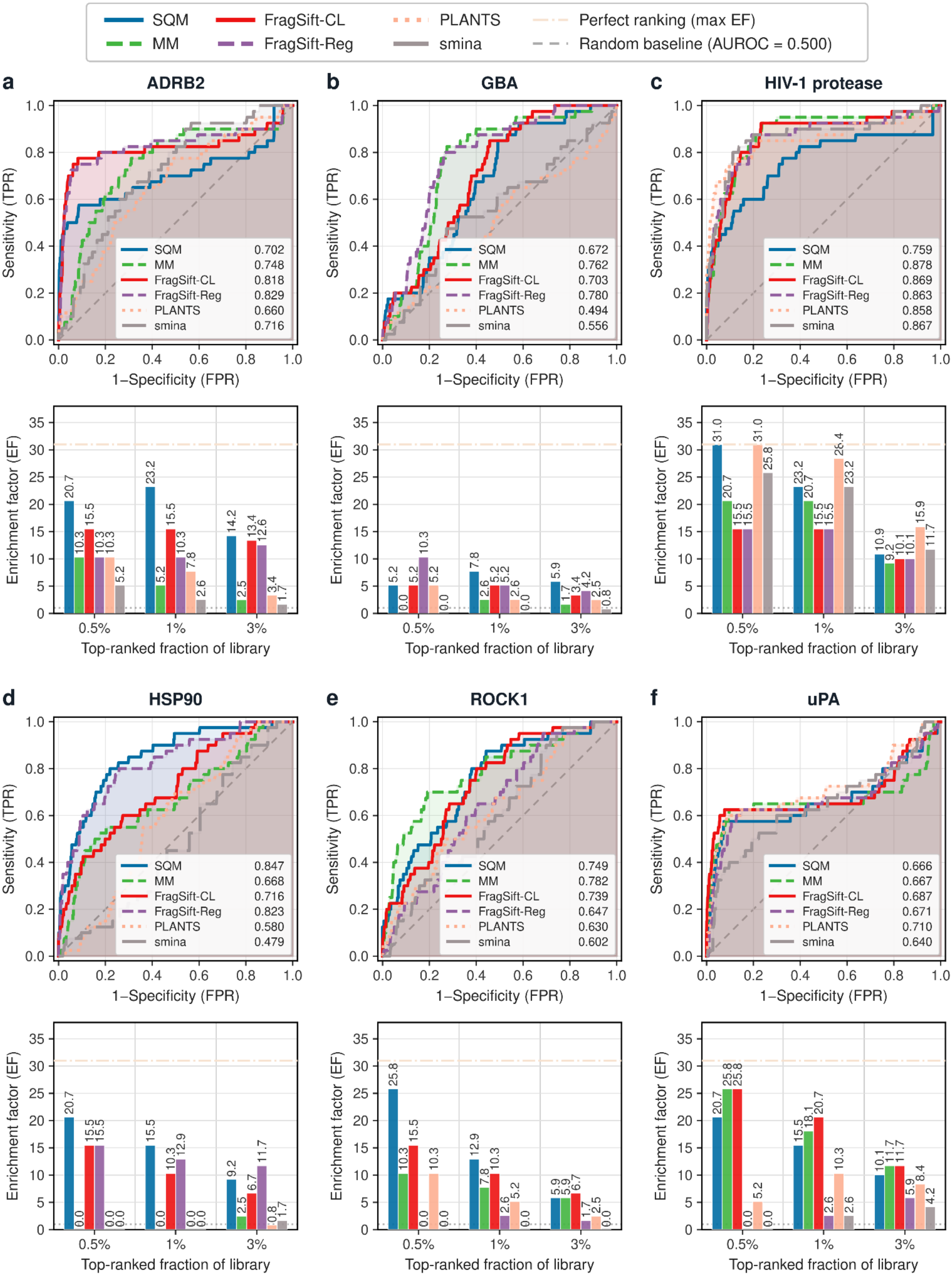
Comparison of docking, physical rescoring, and fragment-trained scoring models on six DEKOIS 2.0 targets: (a) ADRB2, (b) GBA, (c) HIV-1 protease, (d) HSP90, (e) ROCK1, and (f) uPA. For each target, receiver operating characteristic (ROC) curves (top; inset values report area under the ROC curve, AUROC; dashed diagonal, random baseline with AUROC = 0.500) are shown above enrichment factors (EF; bottom) at the top-ranked 0.5%, 1%, and 3% of the library (dash-dotted line, perfect ranking, max EF; dotted line, EF = 1). Six methods are compared: PLANTS with ChemPLP scoring and smina (docking), molecular-mechanics (MM) and semi-empirical quantum-mechanical (SQM) rescoring, and the learned scoring models FragSift-CL and FragSift-Reg. In this comparison, each method’s own scores determine its compound ranking; the learned-model rankings are evaluated without subsequent SQM rescoring. Selection cutoffs are rounded to whole compounds, giving six, twelve, and thirty-seven candidates at 0.5%, 1%, and 3%, respectively. Targets are ordered alphabetically.

**Figure 3.**
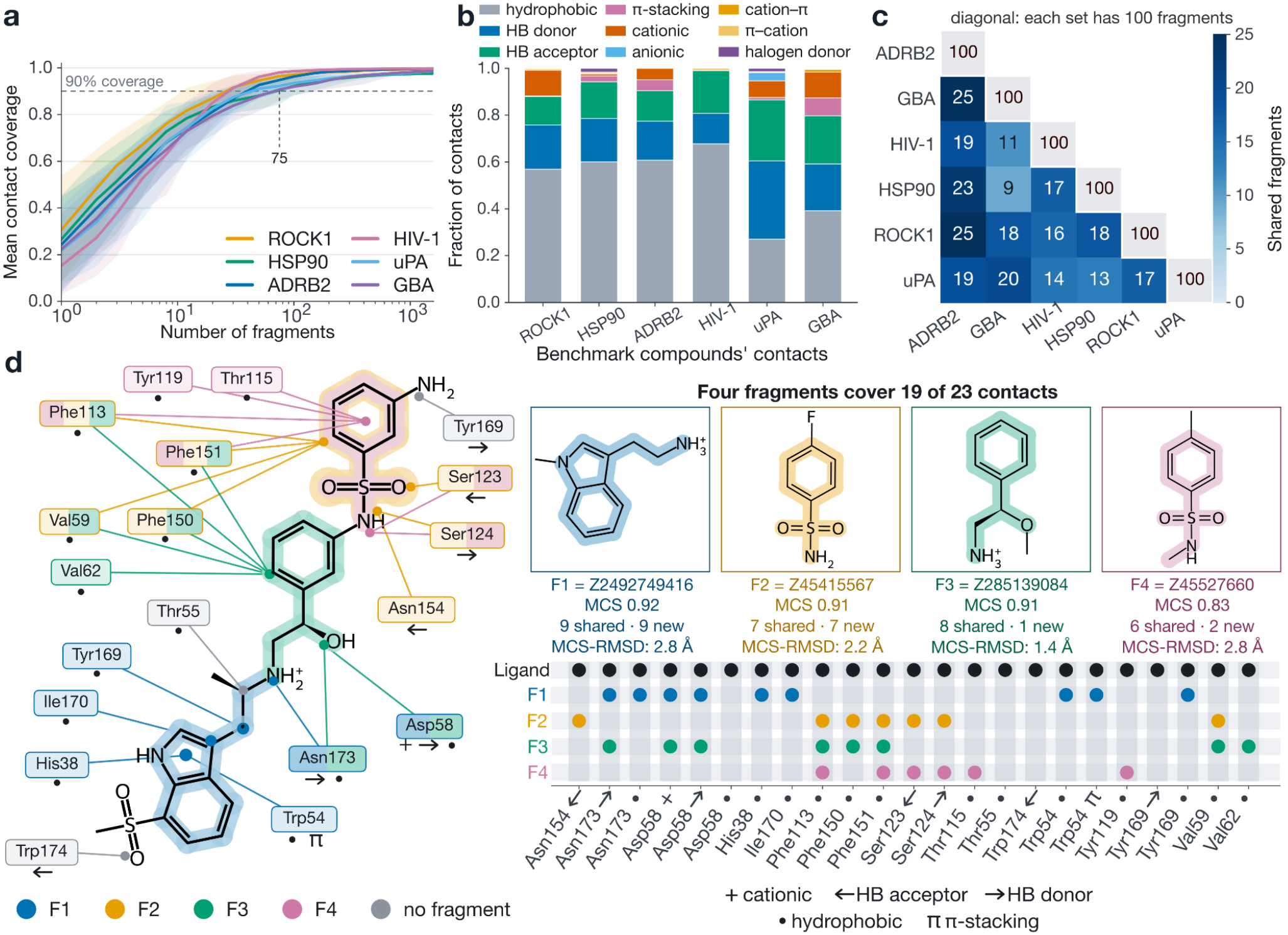
Fragments collectively reproduce contacts formed by larger molecules. Interaction fingerprints were computed against the protein geometry of each optimized pose; each contact is a (protein residue, interaction type) pair. For each of a target’s benchmark compounds we used the configuration with the lowest SQM score across its protonation states; in (a) and (c) each fragment contributes its best-scoring pose. In (b) and (c), a contact is counted once for every benchmark compound that makes it, so contacts common to many compounds weigh more. (a) Mean fraction of a benchmark compound’s contacts contained in the union of a random subset of that target’s fragment library, against subset size (150 draws per size; line, mean over draws and compounds; band, 5th–95th percentile over draws). Seventy-five fragments reach 90% mean coverage on every target. (b) Composition by interaction type of all contacts formed by a target’s benchmark compounds. (c) Number of fragments shared by each pair of target-specific 100-fragment sets, drawn from the fragments scored against all six targets. Each set is grown one fragment at a time, taking at every step the fragment that reproduces the most contacts the set does not already reproduce. Ten to sixteen fragments reproduce every contact; the remaining places are then filled in order of how many contacts each fragment reproduces in total, until every set holds 100 and the six can be compared at equal size. (d) Four fragment configurations collectively reproduce 19 of the 23 contacts formed by benchmark compound BDB50156278 with ADRB2 (mean MCS score, 0.89; mean MCS-RMSD, 2.3 Å). The MCS score is the fraction of a fragment’s heavy atoms in its maximum common substructure (MCS) with the compound; MCS-RMSD is measured over those atoms in place, without superposition. Color shading marks each fragment’s MCS, and each contacting residue carries one symbol per interaction type, colored by the fragments that reproduce it. In the matrix each column is one contact and each row a molecule; Ligand is BDB50156278. Fragments are numbered in the order added; “shared” counts the compound’s contacts a fragment reproduces and “new” those no earlier fragment had reproduced, so the shared counts sum to 30 while the new counts sum to the 19 covered. The four were selected to illustrate the mechanism: fragments resembling part of the compound, added one at a time for complementary contacts. In this figure HB stands for hydrogen bond and HIV-1 stands for HIV-1 protease.

**Figure 4.**
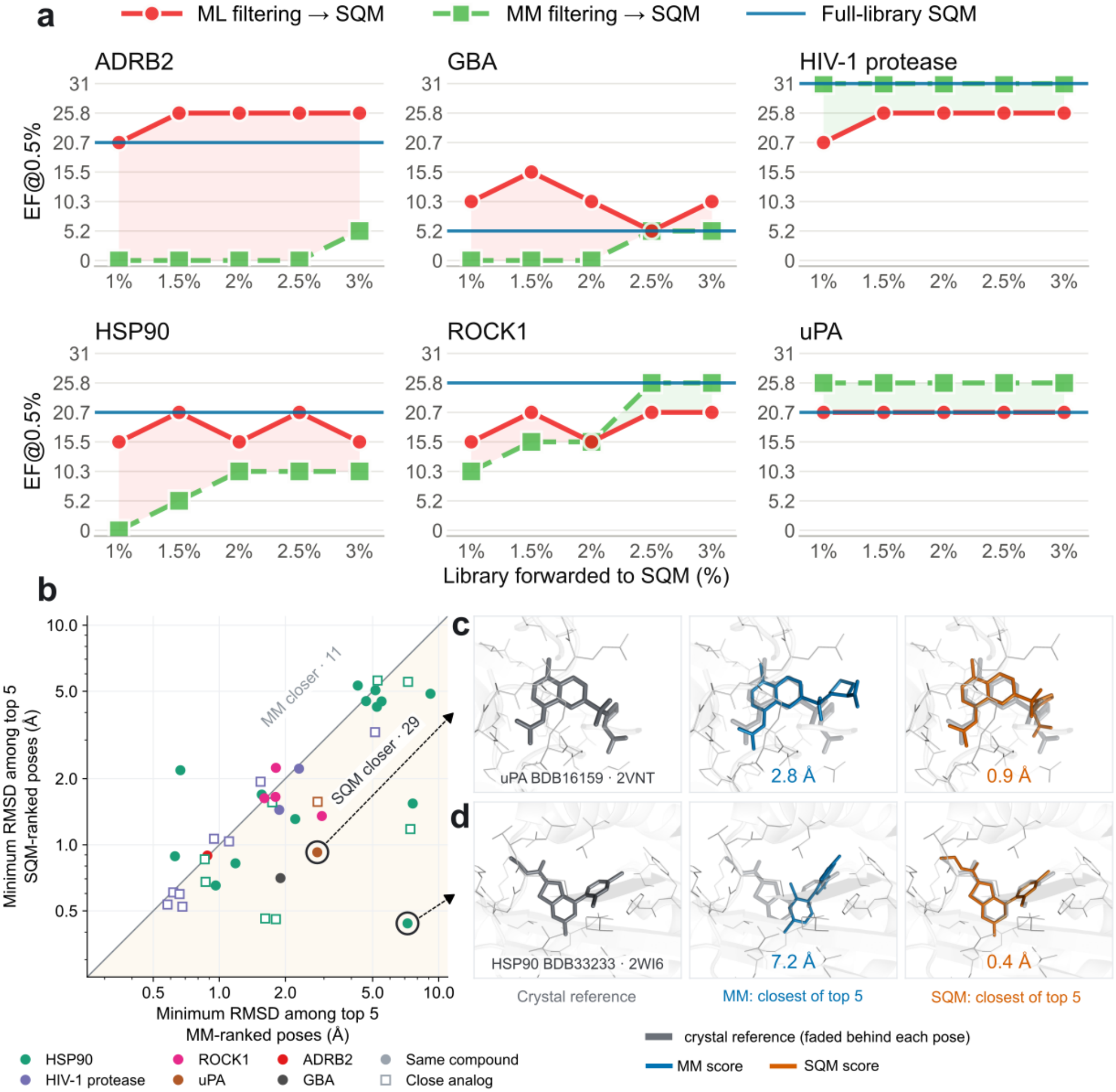
ML filtering and SQM binding-pose selection. (a) Early enrichment (EF@0.5%) as a function of the fraction of each library forwarded to SQM rescoring. Both filtered cascades start from the same MM-refined library and forward the same fraction of compounds to SQM. Red circles show SQM rescoring after ML filtering with FragSift-CL; green squares show SQM rescoring after MM filtering. The blue line shows full-library SQM rescoring. Shading between the curves indicates which cascade achieves higher enrichment after SQM rescoring: red for ML filtering and green for MM filtering. Compounds outside the shortlist receive a score of 0.0 kcal/mol and share tied ranks; evaluation focuses on the top 0.5% of the library. A 3% shortlist reduces the number of compounds undergoing final SQM rescoring by 97%. Results at all tested shortlist depths are provided in Supplementary Table S2. (b) Agreement of selected binding poses with crystallographic references. Each point represents one compound. The axes show the minimum symmetry-corrected root-mean-square deviation (RMSD) to the reference among the five poses ranked highest by MM (horizontal axis) or SQM (vertical axis). Lower RMSD indicates better agreement with the crystallographic reference. Colors identify protein targets. Filled circles indicate the 23 compounds with their own crystallographic structures; open squares indicate the 17 compounds compared with closely related molecules, using only the shared molecular substructure. Points below the diagonal favor SQM (29 compounds); points above it favor MM (11 compounds). Both axes are logarithmic. (c,d) Structural examples corresponding to the two circled points in (b). Each row shows the crystallographic reference alone (gray), followed by the pose closest to that reference among the five highest-ranked poses under MM (blue) and SQM (orange). The reference remains visible in faded gray beneath each predicted pose. (c) uPA compound BDB16159 compared with PDB structure 2VNT: minimum RMSD is 2.8 Å under MM and 0.9 Å under SQM. (d) HSP90 compound BDB33233 compared with PDB structure 2WI6: minimum RMSD is 7.2 Å under MM and 0.4 Å under SQM. The displayed MM pose has a flipped orientation relative to the reference, whereas the SQM pose aligns closely with it.

## Results

### Target-specific datasets and evaluation

We generated target-specific training datasets for six protein targets by docking fragments containing at most 13 heavy atoms into their binding sites (Fig. 1b,e). Small fragments provide a tractable way to sample local interactions. We tested whether models could learn from these interactions to score larger molecules, in which multiple chemical groups occur together. We refined the docked configurations using MM and scored them using SQM. These scores reflect the balance between stabilizing interactions with the protein and energetic penalties, such as atoms being too close together or the fragment adopting a strained shape. The training datasets include both favorable and unfavorable configurations. Lower SQM scores indicate more favorable configurations, whereas higher scores indicate less favorable ones. These computed labels supervised target-specific graph neural networks without experimental binding-affinity labels. We compared contrastive training (FragSift-CL) with direct regression (FragSift-Reg) (Fig. 1c). Both models used the same training data, input features, and graph architecture. We applied the trained scoring models to predominantly larger, drug-sized molecules (Fig. 1f). In the screening cascade, FragSift-CL performs ML filtering after MM refinement, selecting compounds for final SQM rescoring (Fig. 1a).

For each target, both models were selected using the same separate validation set of 500 drug-sized molecules from the ZINC15 database^29^, labeled using the SQM protocol applied to the training fragments (Methods). We evaluated screening performance on six retrospective DEKOIS 2.0 targets: ADRB2, GBA, HIV-1 protease, HSP90, ROCK1, and uPA. Each library contains 40 known active compounds and 1,200 comparison compounds (decoys) matched for physicochemical properties. We compared our two learned scoring models with four baseline rankings: docking scores from PLANTS using ChemPLP scoring^30^ and smina^31^, and MM and SQM rescoring. Both learned models scored the MM-refined configurations selected for SQM rescoring. All methods ranked the same library of 1,240 compounds per target. Each compound was assigned its best score across the binding configurations retained by the corresponding method; compounds with failed calculations were ranked last (Methods).

We evaluated how well each learned model ranked compounds (Fig. 2) and how effectively FragSift-CL selected compounds for subsequent SQM rescoring in the screening cascade (Fig. 4a). We measured screening performance using the enrichment factor (EF), which compares the proportion of known active compounds among the highest-ranked candidates with their proportion in the full library. We focused on the top 0.5% and 1% of each ranking (EF@0.5% and EF@1%), corresponding to six and twelve compounds per target, respectively. These cutoffs reflect the practical need to select a small number of candidates for experimental testing. For example, with 40 known active compounds in a library of 1,240 compounds, recovering four actives among the six highest-ranked compounds gives EF@0.5% = 20.7. Actives are thus about 21 times as frequent in this shortlist as in the full library. For these targets, EF@0.5% and EF@1% range from 0, when no known active compounds appear among the selected candidates, to 31, when all selected candidates are known actives. Higher values indicate better recovery of known active compounds. We also report enrichment at the top 5% and 10% (Supplementary Tables S1 and S2). For the two learned scoring models and four baselines, we additionally report the area under the receiver operating characteristic curve (AUROC) and BEDROC^32^ (α = 20), which gives greater weight to active compounds near the top of the ranking (Supplementary Table S1).

### Fragment-trained models recover active compounds

FragSift-CL recovered known active compounds among the six highest-ranked candidates for every target (EF@0.5%; Fig. 2 and Supplementary Table S1). SQM was the only other method to achieve this across all six targets. FragSift-Reg recovered no actives at this cutoff on ROCK1 and uPA. At the top 1%, both learned models and SQM recovered actives for every target, with EF@1% ranging from 5.17 to 20.67 for FragSift-CL, 2.58 to 15.50 for FragSift-Reg, and 7.75 to 23.25 for SQM. PLANTS, smina, and MM each ranked all known actives below this cutoff on at least one target. These results show that fragment-derived SQM supervision can support the prioritization of known active compounds in libraries dominated by larger molecules.

We compared FragSift-CL with SQM rescoring to assess how closely a model trained on fragment scores reproduces the physical method’s screening performance on larger molecules. SQM matched or exceeded FragSift-CL on early enrichment (EF@0.5% and EF@1%) on five of six targets, with uPA the exception. SQM also achieved higher BEDROC on four targets, although HIV-1 protease was a virtual tie (0.464 versus 0.463); FragSift-CL performed better on ADRB2 (0.594 versus 0.532) and uPA (0.540 versus 0.428). Both methods started from the top 20% of MM-ranked poses per compound and protonation state, rather than the full docking ensemble. Their performance therefore depends on the configurations retained by MM (Methods, Molecular-mechanics (MM) refinement and scoring).

HIV-1 protease and uPA illustrate how the relative performance of docking, physical rescoring, and learned scoring depends on the target. On HIV-1 protease, docking alone produced strong early enrichment: PLANTS reached EF@0.5% = 31.00, tying SQM, and exceeded it at EF@1% (28.42 versus 23.25) and on BEDROC (0.649 versus 0.464). The interactions in its symmetric binding pocket^33^ appear to be captured sufficiently well by ChemPLP that additional physical rescoring does not improve early enrichment on this target. On uPA, FragSift-CL reached EF@0.5% = 25.83, tying MM and exceeding SQM’s 20.67. It also exceeded both methods at EF@1% (20.67 versus 18.08 for MM and 15.50 for SQM). MM already ranked uPA actives well, and the fragment-trained model preserved this strong early enrichment while recovering one more active than SQM among the six highest-ranked candidates.

Within the screening cascade, MM relaxes docked configurations and selects poses for further scoring. We compared FragSift-CL with MM scoring to assess whether the learned model better prioritizes compounds for SQM rescoring. FragSift-CL achieved higher EF@1% on five of six targets; at EF@0.5%, it performed better on four targets and tied on uPA (Fig. 2). HIV-1 protease was the exception, with EF@0.5% of 15.50 for FragSift-CL versus 20.67 for MM. At the 3% cutoff, the standalone rankings contained 62 actives among 222 candidates for FragSift-CL and 40 for MM (Supplementary Table S1). FragSift-CL also agreed more closely with SQM compound rankings than MM did on all six targets (Supplementary Table S7). These results motivate using FragSift-CL for ML filtering after MM refinement, selecting a compound shortlist for final SQM rescoring.

### Fragments reproduce contacts of larger molecules

Training exclusively on fragments (≤13 heavy atoms) is what makes high-throughput quantum-mechanical supervision feasible. SQM cost rises steeply with system size, so a 13-heavy-atom ceiling buys extensive binding-site sampling (47,000–161,000 scored complexes per target; Fig. 1e). Small, relatively rigid fragments also typically converge in far fewer optimization steps and well within the allocated optimization time, whereas larger flexible molecules more often reach the time limit, yielding cleaner, well-converged training configurations. The training fragments and benchmark compounds were largely separated in molecular size and showed low chemical similarity (Supplementary Fig. S1), with no molecule appearing in both sets. The enrichment results therefore test whether models fitted to fragment-derived SQM labels can prioritize active compounds in libraries dominated by larger molecules. That raises a structural question (Fig. 3): can the contacts made by larger molecules be covered by contacts made by fragments?

We used an interaction-coverage analysis based on ProLIF interaction fingerprints^34^ to answer it across all six targets. A contact records the protein residue involved and the type of interaction, such as a hydrogen bond. Seventy-five fragments chosen at random reproduce, on average, 90% of a benchmark compound’s contacts on every target (Fig. 3a). The contacts made by benchmark compounds differ sharply between pockets: hydrophobic contacts are 68% of the total in HIV-1 protease and 27% in uPA, where hydrogen-bond donors dominate instead (Fig. 3b). To test whether a small fragment set could cover a binding site efficiently, we built a separate set for each target by greedy selection: drawing fragments scored against all six targets, we added at each step the fragment that covered the most contacts not yet covered across that target’s benchmark compounds. Selected this way, 10 to 16 fragments covered every contact the benchmark compounds make. To compare the six targets at equal size we extended each set to 100, adding the remaining fragments in order of how many of that target’s benchmark contacts each fragment reproduces on its own. Any two target sets share at most 25 of their 100 fragments (Fig. 3c); of the 410 fragments entering any set, 67% were picked by one target only and none by all six. A compact subset suffices for each pocket, but the sets differ across targets. This indicates the potential for customizing the fragment set for a protein target, but also supports using the full SPF fragment set as a universal training set. For the ADRB2 example, four fragment configurations collectively reproduce 19 of the benchmark compound’s 23 contacts, each sitting where the piece of the compound it resembles sits (Fig. 3d). Together, these findings point to a structural basis for fragment-to-molecule transfer: larger molecules combine local interaction patterns that can already be sampled by smaller fragments.

### Contrastive training improves recovery of active compounds

We next tested whether contrastive training improves the screening performance of fragment-trained models on larger molecules. Contrastive pretraining encourages configurations closer in SQM score to have more similar representations. We compared our contrastive FragSift-CL with end-to-end regression (FragSift-Reg), using the same architecture, input features, and training data (Methods, Model architecture and training). FragSift-CL achieved higher early enrichment on average across the six targets (Fig. 2 and Supplementary Table S1). At EF@0.5%, FragSift-CL achieved higher enrichment than FragSift-Reg on three of six targets (ADRB2, ROCK1, and uPA), matched its performance on HIV-1 protease and HSP90, and recovered one fewer known active compound on GBA. Mean EF@0.5% across the six targets increased from 8.6 to 15.5. The largest gains are on ROCK1 and uPA, where FragSift-Reg finds no actives at all in the top 0.5% while FragSift-CL reaches 15.50 and 25.83. At EF@1%, mean enrichment was 12.9 for FragSift-CL and 8.2 for FragSift-Reg, corresponding to 30 versus 19 known active compounds among the 72 candidates selected across the six targets.

To understand this improvement, we asked whether the learned representation allows larger molecules to be scored using nearby fragment examples. If configurations with similar SQM scores are placed near one another, fragment examples could provide useful scoring information for larger molecules. Under contrastive training, benchmark configurations had a higher share of training configurations among their 15 nearest neighbors on all six targets, averaging 3.7% for FragSift-CL versus 0.8% for FragSift-Reg (Supplementary Table S9), manifesting as greater intermixing of benchmark and fragment conformer embeddings on UMAP projections^35^ (Supplementary Figs. S2 and S3). Nearby training configurations also had more similar SQM scores under contrastive training on all six targets (Supplementary Fig. S4b). We tested whether this organization supports screening by bypassing the trained regression head. Each benchmark configuration was assigned the mean SQM score of its 15 nearest training-fragment configurations, and each compound was ranked by its best-scoring configuration. On matched configuration subsets, this procedure recovered an average of 30 known actives among the 72 candidates selected across the six targets, compared with 19 using the regression representation (95% confidence interval for the difference, 2–20 actives, paired bootstrap p = 0.030, Supplementary Fig. S4a). FragSift-CL recovered more actives at every tested neighborhood size. These results support the interpretation that contrastive training helps make fragment-derived supervision useful for scoring larger molecules.

We also examined how the target-specific models distinguish different configurations of the same molecule, which can form different contacts with the protein and receive different SQM scores. Among sampled DEKOIS benchmark configurations, the nearest neighbor was another configuration of the same compound for 33–47% of FragSift-Reg queries across the six targets and 2–10% of FragSift-CL queries. Same compound configurations accounted for 14–20% of the ten nearest neighbors under FragSift-Reg and 2–5% under FragSift-CL (Supplementary Table S9). This reduced clustering by molecular identity was accompanied by better agreement with SQM when ranking alternative configurations of the same compound: FragSift-CL achieved higher median within-compound Spearman correlations than FragSift-Reg on all six targets (Supplementary Table S8).

### ML filtering preserves enrichment with limited SQM

We next tested whether ML filtering could retain most of SQM’s early enrichment while restricting the expensive calculation to a small fraction of each library. All compounds first underwent docking, MM refinement, and pose filtering to retain configurations for subsequent scoring. We then compared two ways of selecting a compound shortlist: ML filtering using FragSift-CL predictions and MM filtering using MM scores. In both cascades, SQM rescored the retained configurations of the shortlisted compounds to determine the final compound ranking and select binding poses (Fig. 4a). The full-library SQM reference applied the same preceding preparation but rescored retained configurations from all compounds, without compound shortlisting. The ML-filtered cascade uses the residue-level graph model for compound selection while retaining SQM’s explicit atom-level treatment of protein–molecule interactions for final scoring and pose selection (Methods, Model architecture and training). We define shortlist depth as the fraction of the ranked library forwarded to SQM. A 10% shortlist, for example, reduces the number of compounds requiring final SQM rescoring by 90%, with a corresponding reduction in estimated SQM-stage compute under the per-compound budget in Supplementary Table S3.

We evaluated both filtering strategies on each 1,240-compound library at shortlist depths of 1% to 3% in steps of 0.5% (Fig. 4a), and also at 5% and 10% (Supplementary Table S2). With ML filtering, rescoring only 10% of each library matched or exceeded full-library SQM at EF@0.5% on five of six targets. Among the six highest-ranked candidates, recovery was unchanged on GBA, HIV-1 protease, and uPA, increased by one known active compound on ADRB2 and HSP90 (EF@0.5% of 25.83 versus 20.67), and decreased by one on ROCK1. At EF@1%, corresponding to the twelve highest-ranked candidates, recovery was unchanged on five targets and increased by one known active compound on ADRB2 (Supplementary Table S2). Thus, a tenfold reduction in the number of compounds undergoing SQM rescoring largely preserved early enrichment. The cascade requires compounds to rank highly under both the learned model and SQM. Because these rankings differ, ML filtering can exclude decoys that SQM would otherwise place above known actives, occasionally improving early enrichment.

Tightening the shortlist selected by ML reduces SQM evaluations further but increases the risk of discarding active compounds before final scoring. Rescoring 5% of each library kept recovery among the six highest-ranked candidates within one known active compound of full-library SQM on every target. Even at a 1% shortlist, recovery matched or exceeded full-library SQM on ADRB2, GBA, and uPA, although it declined on the other three targets (Supplementary Table S2).

Pooled across the six targets, ML filtering recovered more actives than MM filtering among the six highest-ranked compounds per target at all seven tested shortlist depths (1–10%, Supplementary Table S2). The comparison with MM filtering shows where the learned model makes the greatest difference. At a 1% shortlist, ML filtering recovered two to four known actives among the top six candidates on ADRB2, GBA, and HSP90, where MM filtering recovered no actives. MM filtering performed better on HIV-1 protease and uPA, where MM alone already ranked actives well. Enrichment need not increase steadily as the shortlist expands: newly admitted compounds can displace known actives after SQM rescoring, explaining the fluctuations in Fig. 4a.

Across these six targets, a 3% shortlist selected by ML provides a practical balance between early enrichment and the number of compounds requiring final SQM rescoring (Fig. 4a). Selecting the six highest-ranked candidates per target after rescoring recovers 23 known active compounds among 36 candidates, compared with 24 after full-library SQM rescoring and 20 when MM selects the same-sized shortlist. The corresponding mean EF@0.5% values are 19.81, 20.67, and 17.22, respectively (Supplementary Table S2). Thus, despite rescoring only 3% of the compounds, ML filtering retains 96% of the mean early enrichment achieved by full-library SQM. Shortlist depth can be adjusted to match the available computational budget.

### SQM improves binding-pose selection

Enrichment measures the recovery of active compounds, but does not assess whether their predicted binding poses agree with experimental structures. We therefore compared SQM and MM for binding-pose selection^36^ (Fig. 4b–d). We identified crystallographic references for 40 benchmark compounds across 31 entries in the Protein Data Bank (PDB). For 23 compounds, the reference contained the benchmark compound itself; for the remaining 17, it contained a closely related molecule selected using both substructure coverage and chemical similarity (Supplementary Table S6; per-compound references will be provided in the Zenodo deposit; see Data availability). LigPrep generated multiple protonation or tautomeric states for 16 of the 40 compounds, yielding 58 pose ensembles in total. We pooled poses across all generated states of each compound before selecting its top-scoring poses, matching our screening protocol. After aligning the protein structures, we measured agreement between each predicted pose and its crystallographic reference using symmetry-corrected root-mean-square deviation (RMSD) of heavy-atom positions. For closely related reference molecules, the comparison was restricted to the shared molecular substructure. Lower RMSD indicates closer agreement with the reference binding pose. Each method was evaluated on the poses it produces: MM scores ranked MM-minimized poses and SQM scores ranked SQM-optimized poses, matching the screening cascade.

For each compound, we compared the minimum RMSD to the reference among the five highest-ranked poses under each method. SQM achieved a lower minimum RMSD for 29 of the 40 compounds and MM for 11, with the median decreasing from 1.81 Å under MM to 1.40 Å under SQM (Wilcoxon p = 7.6 × 10⁻⁴; Fig. 4b). A pose within 2 Å of the reference appeared among the three highest-ranked poses for 68% of compounds under SQM, compared with 42% under MM (McNemar p = 0.006). Restricting the analysis to the 23 compounds with their own crystallographic structures gave a similar result: SQM achieved a lower minimum RMSD for 16 compounds and MM for seven, with median values of 1.63 and 2.22 Å, respectively (p = 0.018). The proportion with a pose within 2 Å among the top three was also numerically higher under SQM (61% versus 35%; p = 0.07). HSP90 contributed 22 of the 40 compounds and showed the largest median improvement, from 3.25 to 1.55 Å. Across the remaining 18 compounds pooled from the other five targets, median minimum RMSD decreased from 1.70 Å under MM to 1.21 Å under SQM (p = 0.03). The SQM optimization applied to MM poses moves them only marginally: across the 2,201 poses in this experiment carrying both scores, the median change in RMSD was 0.003 Å, with a mean absolute change of 0.10 Å. Accordingly, when poses are ranked by each score but the RMSD of both is computed on the MM-minimized geometry, the result holds: the median minimum RMSD falls from 1.81 Å under MM ranking to 1.32 Å under SQM ranking (SQM closer for 25 compounds, MM for six, nine tied; Wilcoxon p = 7.5 × 10⁻⁴). The improvement therefore cannot be attributed to the additional optimization and is instead a ranking effect.

These results support retaining all-atom SQM rescoring at the end of the screening cascade to improve recovery of poses close to crystallographic binding modes within the top-ranked set. The analysis is limited by an uneven distribution of compounds across targets, nearly rigid receptors, and the use of static crystal structures as references. A dedicated pose-prediction benchmark would test how broadly this advantage holds; we leave this to future work.

## Discussion

This work shows that fragment-derived training data can guide SQM rescoring while retaining much of the early enrichment of full-library SQM. Rather than relying on experimental binding-affinity labels, our computational method generates target-specific datasets of SQM-scored fragment configurations. Scoring a chemically diverse fragment set throughout the binding site predicts which chemical groups the pocket favors or disfavors, where, and in what geometry. Contrastive training encourages configurations with similar SQM scores to have similar representations, supporting transfer from fragments to larger, drug-sized molecules. The resulting scoring model decides where the expensive calculation is spent: within the screening cascade, ML filtering concentrates final SQM rescoring on a small compound shortlist while retaining most of the early enrichment achieved by rescoring the entire library.

Three aspects of the framework help explain the observed transfer from fragments to drug-sized molecules. First, the training datasets contain roughly 85,000 SQM-scored fragment configurations per target on average. Generated using the same SQM protocol across all six targets, these datasets cover both favorable and unfavorable geometries. This supplies examples of unfavorable interactions without requiring experimental measurements of nonbinding compounds. Second, small sets of fragments collectively reproduce many of the protein contacts formed by larger molecules (Fig. 3). This suggests that local interaction patterns sampled by fragments remain informative when chemical groups are combined in larger molecules. Third, the nearest-neighbor analysis shows that representations shaped by contrastive training support scoring larger molecules directly from labeled fragment examples, with better recovery of active compounds than representations learned by direct regression (Supplementary Fig. S4). Training fragments contain at most 13 heavy atoms and have low chemical similarity to the benchmark compounds, which are typically two to three times larger (Supplementary Fig. S1). Benchmark compounds and their activity labels were absent from training and validation data, supporting the interpretation that the models transfer information learned from fragments to previously unseen, predominantly larger molecules.

The target-specific comparisons illustrate where the learned scoring model adds value (Fig. 2). On HSP90, docking and MM place all known actives below the top 0.5% of the ranking. FragSift-CL recovers three actives among the six highest-ranked compounds without subsequent SQM rescoring, compared with four for SQM. Here, fragment-derived supervision allows the model to retain much of SQM’s screening performance whereas cheaper scoring methods miss promising compounds. The model offers less benefit on HIV-1 protease, where docking with PLANTS already achieves strong early enrichment. On uPA, where MM also performs well, FragSift-CL matches MM at EF@0.5% and exceeds standalone SQM at both EF@0.5% and EF@1%. One possible explanation for this advantage on uPA is that aggregating information across many fragment configurations prioritizes recurring local interaction patterns over configuration-specific fluctuations in SQM scores, potentially reducing sensitivity to individual conformations that receive unusually favorable scores under direct SQM rescoring.

Target-specific learning requires an upfront investment that can be shared across repeated screens of the same protein. Generating the training data requires an estimated 5.7 × 10⁴ CPU core-hours on average (range 3.1 × 10⁴–1.1 × 10⁵ across the six targets) for SQM labeling, with additional single-GPU costs for MM refinement and model training (Supplementary Table S4). Under the resource estimates in Supplementary Tables S3 and S4, forwarding 3% of each library to SQM saves enough CPU core-hours to offset the SQM labeling cost after screening roughly 280 compounds on average (range 150–530), compared with full-library SQM rescoring. Once trained, the model can be reused to screen additional libraries against the same target without retraining. Shortlist depth provides an adjustable trade-off between early enrichment and the SQM budget (Fig. 4a).

Three limitations define the scope of our study. First, the learned model depends on the approximations in its SQM supervision and may inherit systematic scoring errors. The current implementation excludes catalytic metal centers and explicit binding-site water molecules, and allows only limited receptor relaxation. Second, the evidence is retrospective. Six DEKOIS 2.0 benchmark sets, each containing 40 known actives and 1,200 property-matched decoys, test fragment-to-molecule transfer under controlled conditions. Performance on broader chemical libraries and prospectively tested compounds remains to be established. Third, the benefit of contrastive training depends on the target and ranking cutoff. On GBA, FragSift-CL achieved EF@0.5% = 5.17 compared with 10.33 for direct regression, although it matched standalone SQM at this cutoff. ROCK1 and uPA together accounted for the net gain of eight top-six actives over direct regression across the panel.

Several extensions follow from these limitations. On the physics side, explicit treatment of catalytic metal centers^37^ and binding-site waters^38^, together with allowing the protein binding site to adjust around each ligand^39^, could improve the physical supervision and extend the range of targets supported. Machine-learned interatomic potentials could also be explored for conformational sampling^40^. On the data side, fragment libraries could be tailored to the chemistry of particular target classes. Uncertainty-guided sampling could prioritize SQM labeling of fragment configurations for which model predictions are least certain, creating an active-learning loop^41^. On the learning side, the fragment datasets provide a resource for testing alternative scoring objectives and molecular representations, including all-atom descriptions and representations augmented with electron-density information^42^. A further direction is to test whether fragment-derived physical supervision can improve the ranking of candidate poses generated by docking or co-folding methods such as DiffDock^43^, AlphaFold 3^44^, and Boltz-2^45^. Once models have been trained for several proteins, compounds selected for one target could also be screened against the others to flag possible unintended binding. This would reuse the trained models, while requiring docking and MM refinement for each additional protein.

Structure-based virtual screening has long forced a trade-off between scoring accuracy and library throughput. Our computational method generates SQM-labeled fragment datasets for target-specific learning without experimental affinity labels or previously known binders. Models trained on these datasets transfer to ranking larger, drug-sized molecules, with contrastive training improving early enrichment. Forwarding a 3% FragSift-CL shortlist to SQM reduces the dominant computational cost 33-fold. Across six retrospective targets, the cascade still retains 96% of the mean early enrichment (EF@0.5%) achieved by full-library SQM rescoring, demonstrating how fragment-to-molecule transfer can make quantum-mechanical scoring practical at virtual-screening scale.

## Methods

### Benchmark targets

We evaluated the framework on six targets from the DEKOIS 2.0 benchmark library^28^ (ADRB2, GBA, HIV-1 protease, HSP90, ROCK1, and uPA) chosen to span diverse protein families, pocket polarities, and conformational regimes^28,46^. In the original DEKOIS 2.0 benchmark, standard docking programs (Glide, GOLD, and AutoDock Vina) showed poor or inconsistent early enrichment on ADRB2, HSP90, ROCK1, GBA, and uPA (Supplementary Table S5). We included HIV-1 protease as a positive control where all three docking programs placed actives among the top six compounds (Supplementary Table S5; Table S8 in ref. 28). Metalloproteins were excluded because explicitly modeling catalytic metal coordination requires additional force-field and SQM adjustments.

These six targets challenge scoring functions through distinct binding-site architectures. ADRB2 (β₂-adrenergic receptor) features a solvent-accessible, negatively charged cleft lined by an extended aromatic network alongside canonical catecholamine-binding residues^47^, whereas HSP90 (N-terminal ATPase domain) presents a deep ATP-binding pocket combining hydrophobic surfaces with conserved direct and water-mediated polar contacts^48^. HIV-1 protease forms a symmetric active site flanked by two catalytic aspartates (Asp25) and two β-hairpin flaps^33^, while ROCK1 represents a protein kinase ATP-binding site in which catalytic Asp216 adopts an active-like conformation^49^. Finally, GBA (β-glucocerebrosidase) contains a glycoside-hydrolase active site housing two catalytic glutamates bordered by aromatic and hydrophobic residues^50^, and uPA (urokinase plasminogen activator) is a serine protease whose negatively charged, Asp189-centered S1 pocket binds positively charged P1 groups that often challenge classical force fields^51^.

### Data preparation

#### Ligand preparation

Ligand structures were processed with Schrödinger LigPrep^52^ for protonation-state and tautomer enumeration. Per-compound rotatable-bond counts were obtained using RDKit^53^ and used to scale the number of docking poses, thereby preventing bias against flexible scaffolds. Total molecular formal charges were read from the LigPrep structures with Open Babel^54^. Each ligand was then pre-optimized at the PM6-D3H4X level^55^ in the COSMO^56^ implicit solvent (ε = 78.4) using MOZYME linear scaling in MOPAC^57^. Per-atom formal charges (from closed-shell valence rules and functional-group SMARTS patterns) and explicit π-bond connectivity (SETPI) were parsed from the ligand bond graph via Open Babel^54^ and Pybel^58^ and supplied directly in the MOPAC input, bypassing MOZYME’s default Lewis-structure generation. GAFF2^59^ parameters and AM1-BCC^60^ partial charges were generated with Antechamber (AmberTools)^61^ on the SQM-optimized geometry. Atom and bond ordering were preserved across all format conversions, preventing topology drift between docking, MM, and SQM stages.

#### Protein preparation

Protein structures were prepared in two stages. Receptor structures were taken from the Protein Data Bank (PDB)^62^: 3NY9 (ADRB2), 2WCG (GBA), 2AQU (HIV-1 protease), 1UYG (HSP90), 4W7P (ROCK1), and 3MWI (uPA). Initial cleanup used Schrödinger’s Protein Preparation Wizard^63^. Side-chain protonation states were refined with PROPKA^64^ at the experimental pH, and a brief minimization removed steric clashes. Cleaned structures were converted to PDB format and prepared for AMBER: pdb4amber (AmberTools) standardized atom names and residue records, and tleap generated the topology with the AMBER ff14SBonlysc protein force field^65^. Cysteine pairs with Sγ–Sγ ≤ 3.0 Å were renamed CYX and explicitly bonded. A final OpenMM 8.1^66^ minimization, restricted to residues involved in steric clashes, removed residual artifacts introduced by hydrogen addition or missing side-chain atoms.

### Molecular docking

For each ligand, up to 200 raw conformers were generated with CDPKit-CONFORGE^67^ (stochastic mode, 25 kcal/mol energy window) and minimized in OpenMM 8.1^66^ under the OBC2 (igb5) generalized Born implicit solvent model^68^. Average-linkage hierarchical clustering on aligned heavy-atom RMSD capped the representative set at 16 conformers, using all available conformers when fewer than 16 remained. Docking selected the lowest-energy conformer from each cluster rather than the single global minimum, preserving torsional diversity across rings and macrocycles. PLANTS (ChemPLP scoring function)^30^ and smina^31^ each performed 16 independent docking runs per ligand, starting one run from each representative conformer (cycling through the pool when fewer than 16 conformers survived clustering), yielding 32 docking runs per ligand in total. Each docking run searched for candidate binding poses within a binding-site volume centered on the crystallographic binding site (geometric center of the co-crystallized ligand), defined as a 10 Å radius sphere for PLANTS and a matching 20 Å cubic box (edge length equal to the sphere diameter) for smina, following each program’s native site specification. Each run generated 10 + *N*_rot_ output poses (a baseline of 10 poses plus one additional pose per rotatable bond, where *N*_rot_ is the rotatable-bond count) so that flexible compounds were not under-sampled.

### Molecular-mechanics (MM) refinement and scoring

Each surviving docking pose was rescored with an implicit-solvent binding energy (Eq. 1) after OpenMM minimization and short Langevin equilibration of the protein–ligand complex. This step refined pose geometries with full binding-site flexibility, produced minimized structures suitable for subsequent SQM rescoring, and generated an MM binding score that controlled which poses advanced. For each pose, the complex topology was assembled via tleap. The ligand used its GAFF2 and AM1-BCC parameters from Data preparation. The protein used ff14SBonlysc with disulfide records inherited from Protein preparation, and the OBC2 (igb5) implicit solvent model^68^ was set for the subsequent minimization.

#### Geometry optimization and equilibration

Complexes were minimized and annealed with OpenMM 8.1^66^. Minimization used L-BFGS^69^ with a two-tier restraint scheme. Residues whose atoms lay within 8 Å of any ligand atom were fully flexible, while the rest of the protein was restrained with a 50 kcal/mol/Å² harmonic potential to preserve fold integrity. Ligand atoms were unrestrained throughout. A 10 Å non-bonded cutoff was used. Each minimized complex was then annealed for 4,000 Langevin steps (2 fs time step, 1 ps⁻¹ friction, 0.154 M effective salt screening) under the same restraint scheme, heating from 100 K to 300 K over the first quarter of the run, holding at 300 K for the middle half, and cooling back to 100 K over the final quarter, followed by a final L-BFGS minimization. The annealing sampled local backbone and side-chain rearrangement compatible with the bound ligand, providing a relaxed ensemble of structures for scoring.

#### MM binding energy evaluation

A ligand can form favorable interactions with the protein while adopting an energetically costly geometry, so our MM binding score accounts for both protein–ligand interactions and the ligand’s conformational strain. To evaluate whether complex formation lowers the energy relative to the separated components, we subtracted two reference energies from the energy of the post-annealing minimized complex (*E*_complex_): the isolated protein kept in its bound geometry (*E*_protein, local_), and the isolated ligand in a low-energy solution conformation (*E*_ligand, min_). Each energy was computed in OpenMM as a single-point calculation with atomic positions held fixed, using OBC2 (igb5) implicit solvent and no non-bonded cutoff so that long-range electrostatics were captured fully, yielding the MM binding score, *Score*_MM_:

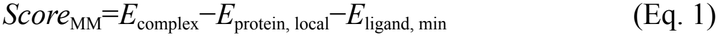

More negative scores indicate a more favorable binding energy. To obtain the global ligand reference minimum for each compound, we minimized the ligand extracted from each bound pose in OpenMM without the protein and took the lowest energy found across all minimized pose ligands and the pre-docking conformational search. Because this reference is relaxed rather than fixed in the bound geometry, the conformational strain penalty (*E*_ligand, bound_ − *E*_ligand, min_) is already included in Eq. 1 and is not added separately. No hard upper threshold was imposed on MM ligand strain, because force-field strain estimates vary across chemotypes and frequently relax substantially upon subsequent SQM optimization.

### Semi-empirical QM scoring

SQM rescoring evaluates protein–ligand interactions using an electronic-structure model, allowing the charge distribution to respond to the molecular environment. The score retains the same interpretation as the MM score: favorable protein–ligand interactions are balanced against the energy cost of adopting the bound ligand geometry (Eq. 2). These scores provide both the fragment-training labels and the final scores in the screening cascade. The subsections below describe MM-based pose filtering, definition of the ligand reference state, complex optimization, and SQM binding energy evaluation. Calculations were parallelized using HyperQueue^70^ for HPC-scale parallelism. Complex and reference energies were evaluated at the PM6-D3H4X level using MOZYME linear scaling and COSMO implicit solvent (ε = 78.4). Geometry optimizations used MOPAC’s default COSMO surface resolution for efficiency, while single-point energy calculations at fixed atomic positions used a finer solvent-surface discretization (NSPA = 92 segments per atom).

#### Pose filtering

To reduce repeated calculations on nearly identical configurations, we clustered MM-refined poses separately for each compound and protonation state using symmetry-corrected RMSD (spyrmsd^71^; complete-linkage hierarchical clustering with a 0.5 Å cutoff), retaining the pose with the lowest, most favorable MM score from each cluster. These representatives were then ranked by MM score, and the best 20% were retained for further scoring, with at least one pose retained per compound and protonation state. For fragment-training data generation, we retained 50% to obtain SQM labels for a broader range of configurations. This step selected poses within each compound. In the ML-filtered screening cascade, the learned model subsequently scored the retained poses and selected a compound shortlist for final SQM rescoring (Fig. 1a).

#### Ligand reference state

To account for the energy cost of adopting the bound geometry, we first determined a low-energy in-solution reference energy for each ligand, *E*_ligand,min_, using two complementary searches. First, CDPKit-CONFORGE^67^ generated up to 500 conformers using the MMFF94s^72,73^ force field and a 25 kcal/mol energy window (1,000 iterations per torsional pattern, electrostatics disabled to promote torsional diversity; for molecules with flexible or bridgehead centers, configurations were enumerated and sampled in parallel across CPUs). Similar conformers were clustered at a 1.0 Å spyrmsd cutoff, and the lowest-MMFF94s-energy representative per cluster was optimized at the PM6-D3H4X/COSMO level using MOZYME. Second, during complex processing, the ligand was extracted from each bound pose and freely optimized without the protein at the same SQM level, recovering low-energy conformations missed by the independent conformer search, including alternative ring conformations. *E*_ligand,min_ was taken as the lowest SQM energy (reported by MOPAC as the heat of formation) found across both searches.

#### Complex optimization

We further relaxed each retained MM-refined protein–ligand configuration using SQM, allowing the ligand and nearby hydrogen-bonding hydrogens to adjust under the energy model used for final scoring. To limit computational cost, the protein was truncated around the ligand before optimization by retaining all whole residues with any atom within 8 Å of the ligand (bridging single-residue sequence gaps to preserve backbone continuity) and capping severed chain ends with acetyl (ACE) and N-methyl (NME) groups. The resulting complex was optimized at the PM6-D3H4X/COSMO level using MOZYME. All ligand atoms were free to move, whereas all protein heavy atoms remained fixed; protein relaxation was restricted strictly to hydrogen atoms within 4 Å of any ligand atom, allowing local hydrogen-bond-network adjustment without moving the protein scaffold. Geometry optimization was limited to 300 MOPAC cycles; if convergence was not reached within this limit, the last available configuration was retained for scoring.

#### SQM binding energy evaluation

We used the same energy comparison as in MM scoring, now evaluated at the SQM level. A single-point calculation on the optimized complex with atomic positions held fixed yielded *E*_complex_. *E*_protein,local_ was obtained by removing the ligand from the optimized complex and evaluating the remaining truncated protein region at its fixed bound geometry. Subtracting this protein energy and the relaxed ligand reference energy, *E*_ligand,min_, from the complex energy gave the SQM binding score:

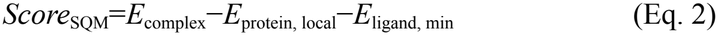

More negative scores indicate a more favorable binding energy. As in Eq. 1, conformational strain is already included in *Score*_SQM_ through the choice of *E*_ligand,min_ as the ligand reference: the penalty *E*_ligand,bound_ − *E*_ligand,min_ is therefore not added separately. To identify configurations in which the ligand adopts an unusually costly geometry, we also computed *E*_ligand,bound_ explicitly via a single-point calculation on the bound ligand extracted from the optimized complex with its geometry held fixed, yielding *E*_strain_ = *E*_ligand,bound_ − *E*_ligand,min_ as a separate diagnostic. For standalone SQM screening and SQM rescoring in the cascade, optimized poses with ligand strain above 15 kcal/mol were excluded before selecting each compound’s best SQM score. This strain cutoff was not applied to model training, the embedding analyses, or the Spearman correlation analyses in Supplementary Tables S7 and S8. Poses without a finite SQM label of at most 100 kcal/mol were excluded from the training and validation sets and from the Spearman correlation analyses in Supplementary Tables S7 and S8; compounds that failed at any pipeline stage were still retained in the enrichment rankings (see Benchmarking and evaluation metrics). The within-compound correlations in Supplementary Table S8 were computed on compounds with at least three labeled poses and non-constant predicted and reference scores.

### Benchmarking and evaluation metrics

For each target, every method ranked the same library of 1,240 compounds: 40 actives and 1,200 property-matched decoys from the DEKOIS 2.0 collection. Each compound was assigned its best score across all retained poses and protonation states, and the most negative scores ranked highest. Compounds that failed at any pipeline stage were retained in the ranking and assigned the worst score.

Enrichment factors (EF) were the primary metric. For a library of N compounds containing A actives, the enrichment factor at the top fraction x is EFₓ = (aₓ / nₓ) / (A / N), where nₓ is the number of compounds in the top fraction (x × N, rounded to the nearest integer, with a minimum of one), and aₓ is the number of actives among them. EF is bounded above by EFₓᵐᵃˣ = [min(nₓ, A) / nₓ] / (A / N); for 40 actives in 1,240 compounds this bound is 31 at both x = 0.5% and x = 1%, since the top six or twelve positions can hold at most six or twelve actives. EF@0.5% and EF@1% were treated as the decision-relevant fractions, because a prospective screen advances only the top of the ranked list.

Ranking quality independent of any score threshold was assessed with the receiver operating characteristic curve and the area under it (AUROC). AUROC weights all regions of the ranked list equally and is therefore insensitive to whether actives concentrate at the very top, so Boltzmann-Enhanced Discrimination of ROC (BEDROC) was also computed^32^. BEDROC applies an exponential weight that rewards actives appearing early; we used α = 20, which concentrates approximately 80% of the weight in the top 8% of the list. Both metrics summarize the entire ranking and were therefore computed for the standalone methods only (Supplementary Table S1): in the hybrid configurations, compounds outside the SQM shortlist were unscored and shared a single tied rank, which made any whole-list metric meaningless, so the hybrid pipeline was evaluated on early enrichment alone.

#### Statistical analysis

We used two-sided Wilcoxon signed-rank tests to compare paired minimum pose RMSDs across compounds (Fig. 4b) and local SQM label smoothness across targets (Supplementary Fig. S4b). We used McNemar tests to compare whether a pose within 2 Å of the reference appeared among the three highest-ranked poses. For active recovery at 15 neighbors (Supplementary Fig. S4a), we resampled compounds with replacement within each target and redrew the shared active-pose subsample in each of 2,000 paired bootstrap replicates. We report the 95% percentile interval and a two-sided bootstrap tail probability, calculated as twice the smaller fraction of bootstrap differences at or below zero or at or above zero. Figure bands show 5th–95th percentiles across the sampling draws described in their captions. We used Spearman correlation to compare MM and model rankings with SQM across scored compounds (Supplementary Table S7) and within compounds with at least three labeled poses and variation in both scores (Supplementary Table S8).

#### Generation of SQM-labeled fragment datasets

We generated target-specific training datasets by applying the computational method above to small fragments, using their SQM scores as supervision for learning to score larger molecules. For each target the training set was built from the 1,164 fragments of the Enamine Single Pharmacophore Fragments (SPF) library^26^ with at most 13 heavy atoms (Fig. 1b). Each fragment carries a single pharmacophore, meaning one polar group or other distinct binding moiety. This gives a chemically diverse pool of building blocks whose local interactions approximate those that drug-like ligands form within a binding site. Protonation-state enumeration with LigPrep expanded the 1,164 structures to 1,600 training inputs.

These inputs were processed through the same physics stages as the screening cascade (Fig. 1a,b; see Molecular docking, Molecular-mechanics (MM) refinement and scoring, and Semi-empirical QM scoring), without the ML-filtering step: ensemble docking with PLANTS and smina, MM refinement and pose filtering, and SQM rescoring. One setting differed from the screening protocol: the MM-based pose filter was raised from the top 20% to the top 50% of MM-ranked poses per fragment, so more poses per fragment, spanning both favorable and unfavorable binding-site geometries, carried an SQM label into training.

Each training example consists of a protein–fragment configuration paired with its SQM score. Multiple configurations of the same fragment therefore provide different examples of how that fragment can interact with the binding site, spanning favorable and unfavorable interactions. The median number of SQM-scored conformers per molecule ranged from 29 (HIV-1 protease) to 106 (GBA), with per-target standard deviations of 12–29, reflecting binding-site geometry and the number of viable docking solutions each target accommodates. Across the six targets the mean was 57 conformers per molecule, yielding between 47,000 and 161,000 SQM-scored protein–fragment complexes per target, with an average of about 85,000.

The 13-heavy-atom ceiling keeps the training fragments far smaller than the benchmark compounds, whose median size is two to three times larger. A small number of benchmark compounds nonetheless fall inside the training size range, most of them in GBA; chemical similarity between the two sets remains low throughout (Supplementary Fig. S1).

### Model architecture and training

#### Architecture

Following GEMS^9^, each complex is represented as a heavy-atom graph over ligand atoms and binding-site protein residues, where a residue is included if any of its atoms lies within 5 Å of a ligand atom (Fig. 1c). Ligand atom nodes carry RDKit-derived chemical features: one-hot encodings of element type, hybridization, number of attached hydrogens, heavy-atom degree and chirality, together with ring-membership and aromaticity flags, formal charge and atomic mass. Residue nodes carry a one-hot encoding of amino-acid type concatenated with per-residue ESM-2^74^ and Ankh^75^ protein language-model embeddings. Edges connect covalently bonded ligand atoms and each ligand atom to its contacting residues. Covalent edges are annotated with bond length, bond order, conjugation, ring membership and stereochemistry; ligand–residue edges with the distances from the ligand atom to the residue’s backbone N, Cα, C and virtual Cβ atoms. A molecule-level ChemBERTa-2^76^ embedding of the ligand initializes the global graph state, which is refined over two message-passing layers with GATv2 attention^77^ and read out by a regression head.

#### Models compared

Two models were trained per target on identical data, features, and architecture, differing only in the objective and training procedure: **FragSift-CL**, trained with the two-stage contrastive procedure below, and **FragSift-Reg**, trained end-to-end with a root mean-squared-error loss (RMSE).

#### Training objective

We tested whether contrastive training improves transfer to larger molecules by organizing fragment configurations according to SQM-score similarity. Models were trained with Rank-N-Contrast (RNC), a two-stage contrastive objective for regression reported to generalize better than direct regression^27,78^. In the first stage the graph encoder is trained with a ranking-based contrastive loss: for each anchor, the remaining samples in the batch are ordered by their distance in label space, and the loss places pairs closer in SQM energy closer in embedding space than pairs farther apart. In the second stage the encoder is frozen and a regression head is trained on the resulting representations to predict the SQM score.

#### Model selection and early stopping

Both models were evaluated on the same fixed held-out set of 500 molecules randomly sampled from ZINC15^29^. Scoring these molecules with the same SQM protocol used for the training fragments yielded between 7,900 and 26,700 scored conformers per target. FragSift-Reg was trained end-to-end, using the mean per-GPU validation Spearman correlation for both early stopping and best-checkpoint selection. FragSift-CL used a two-stage approach: the contrastive stage ran for a fixed number of epochs without validation-based stopping, whereas the frozen-encoder regression stage used the same validation set and Spearman criterion for early stopping and checkpoint selection as FragSift-Reg. The selection criteria are identical wherever they apply, so the comparison between the two models in Results isolates the effect of the added two-stage contrastive training procedure in FragSift-CL. Full architecture dimensions, optimization hyperparameters, software versions, and random seeds are provided in Supplementary Note 1 and Supplementary Table S10.

## Data availability

All data supporting this study will be made publicly available in Zenodo at https://doi.org/10.5281/zenodo.24684928 upon publication: the training fragment sets, validation set molecules, and benchmark ligands and decoys in their docked, MM-minimized, and SQM-optimized complexes with MM and SQM labels for all six targets; the per-compound score tables underlying every reported enrichment value; the crystallographic references and per-compound binding-pose selection results underlying Fig. 4 and Supplementary Table S6; and the trained FragSift-CL and FragSift-Reg weights. Benchmark sets were obtained from DEKOIS 2.0 (http://www.dekois.com/; ref. 28), validation molecules from ZINC15 (https://zinc15.docking.org/; ref. 29), and receptor structures from the Protein Data Bank (PDB IDs 3NY9, 2WCG, 2AQU, 1UYG, 4W7P, and 3MWI; crystallographic pose-selection reference PDB IDs are listed in Supplementary Table S6). Structures of compounds were taken from the Single Pharmacophore Fragments library (SPF-1500) of Enamine Ltd. (Kyiv, Ukraine; https://enamine.net). Enamine Ltd. permits the release of the derived data under CC BY 4.0. The 3D complexes and interaction energies were generated by the authors.

## Code availability

All custom code for data preparation, model training, inference, and evaluation will be made publicly available in a GitHub repository and archived on Zenodo upon publication. Third-party software (PLANTS, smina, OpenMM, MOPAC, AmberTools, Open Babel, CDPKit-CONFORGE, spyrmsd, RDKit, HyperQueue, Schrödinger LigPrep, Schrödinger Protein Preparation Wizard and PROPKA, and the ESM-2, Ankh, and ChemBERTa-2 checkpoints) must be obtained from their respective distributors; versions and run parameters are reported in Methods, Supplementary Table S10, and Supplementary Note 1.

## Acknowledgements

Funded by the European Union. This work was supported by the European Union’s Horizon 2020 research and innovation programme under Grant Agreement No. 857560 (CETOCOEN), by the European Union’s Horizon Europe Framework Programme under Grant Agreement No. 101136607 (CLARA), by ERC grant FRONTIER (No. 101097822), and by the European Union’s Horizon Europe research and innovation programme under Grant Agreement No. 101120237 (ELIAS) and under the Marie Skłodowska-Curie grant agreement No. 101226960 (ELEGANCE). It was further co-funded by the European Union under the Programme Johannes Amos Comenius of the Ministry of Education, Youth and Sports of the Czech Republic through the project “Center for Artificial Intelligence and Quantum Computing in System Brain Research” (reg. no. CZ.02.01.01/00/23_029/0008437), the national complement to CLARA. It was also co-financed with the state support of the Technology Agency of the Czech Republic within the National Centres of Competence Programme (project RETEMED, No. TN02000122). In addition, it was supported by the Grant Agency of the Czech Republic (No. 25-18233M) and by the Grant Agency of the Czech Technical University in Prague, grant No. SGS25/092/OHK3/2T/13. Views and opinions expressed are however those of the author(s) only and do not necessarily reflect those of the European Union, the European Commission, the European Research Executive Agency or the European Research Council Executive Agency. Neither the European Union nor the granting authorities can be held responsible for them.

Compute resources and infrastructure were supported by the Ministry of Education, Youth and Sports of the Czech Republic through the e-INFRA CZ (ID:90254), ELIXIR-CZ (ID:LM2023055), and RECETOX RI (ID:LM2023069) projects and by the European Union’s Horizon Europe project CLARA (No. 101136607). We acknowledge VSB – Technical University of Ostrava, IT4Innovations National Supercomputing Center, Czech Republic, for awarding this project access to the Karolina supercomputer and the LUMI supercomputer (OPEN-37-11), owned by the EuroHPC Joint Undertaking, hosted by CSC (Finland) and the LUMI consortium.

## Author contributions

All authors contributed to the conception and design of the study. S.M.E. developed the physics-based computational method and generated the SQM datasets. J.K. developed and implemented the machine-learning scoring method and trained the models. S.M.E. and J.K. conducted the computational experiments, analyzed the results, and prepared the visualizations. J. Sedlar and D.B. contributed to the interpretation of the results. S.M., J. Sedlar, J.D., J. Sivic, and D.B. supervised the research. J.D., J. Sivic, and D.B. acquired funding. All authors contributed to writing and reviewing the manuscript and approved the final version.

