## Supplementary Information for "FragSift: Learning from Quantum-Scored Fragments Enables Efficient Molecular Screening"

†These authors contributed equally to this work.
*These authors jointly supervised this work.
Correspondence and requests for materials should be addressed to Josef Sivic (josef.sivic@cvut.cz) or David Bednar (david.bednar@recetox.muni.cz).


**Data attribution.** Structures of compounds were taken from the Single Pharmacophore Fragments library (SPF-1500) of Enamine Ltd. (Kyiv, Ukraine; https://enamine.net). Enamine Ltd. permits the release of the derived data under CC BY 4.0. The 3D complexes and interaction energies were generated by the authors.

### Table of Contents



| Item | Title | Page |
|---|---|---:|
| **Supplementary Figures** | | |
| **Supplementary Figure S1** | Separation between the fragment training set and the benchmark compounds | 3 |
| **Supplementary Figure S2** | Embedding structure of the two learned models, part 1 of 2 (ADRB2, GBA, HIV-1 protease) | 4 |
| **Supplementary Figure S3** | Embedding structure of the two learned models, part 2 of 2 (HSP90, ROCK1, uPA) | 5 |
| **Supplementary Figure S4** | The contrastive advantage is a property of the embedding, not of the regression head | 6 |
| **Supplementary Tables** | | |
| **Supplementary Table S1** | Method-level ranking metrics on the DEKOIS 2.0 panel | 7 |
| **Supplementary Table S2** | Enrichment factors for the ML-filtered and MM-filtered screening cascades | 8 |
| **Supplementary Table S3** | Per-compound resource budget by pipeline step | 10 |
| **Supplementary Table S4** | One-time computational cost of dataset generation and model training for each target | 11 |
| **Supplementary Table S5** | Early enrichment in the original DEKOIS 2.0 study and the present study | 12 |
| **Supplementary Table S6** | Crystallographic references and binding-pose selection results, summarized by target | 13 |
| **Supplementary Table S7** | Agreement of MM and learned-model benchmark compound rankings with SQM | 14 |
| **Supplementary Table S8** | Agreement with SQM when ranking poses within each compound | 14 |
| **Supplementary Table S9** | Neighborhood composition around benchmark poses | 15 |
| **Supplementary Table S10** | Software versions and computational environments | 16 |
| **Supplementary Notes** | | |
| **Supplementary Note 1** | Model training technical details | 17 |

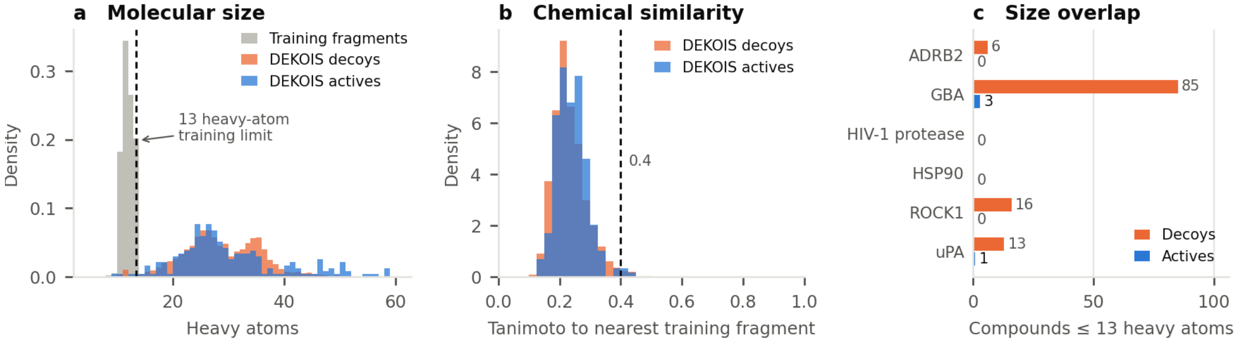


**Supplementary Figure S1. Separation between the fragment training set and the benchmark compounds.** (a) Heavy-atom distributions of the training fragments and of the DEKOIS actives and decoys, pooled over the six targets. Training fragments are capped at 13 heavy atoms (dashed line) and have a median of 11, against a median of 27 for the benchmark compounds. (b) For each benchmark compound, the highest ECFP4 Tanimoto similarity to any fragment in that target's training set. The median is 0.23 and fewer than 2% of compounds reach 0.4, the conventional threshold for chemical relatedness. (c) Number of benchmark compounds per target that fall inside the training size range. Two targets, HIV-1 protease and HSP90, contain none; the overlap is concentrated in GBA. No benchmark compound is itself a training fragment, so no molecule appears in both sets.

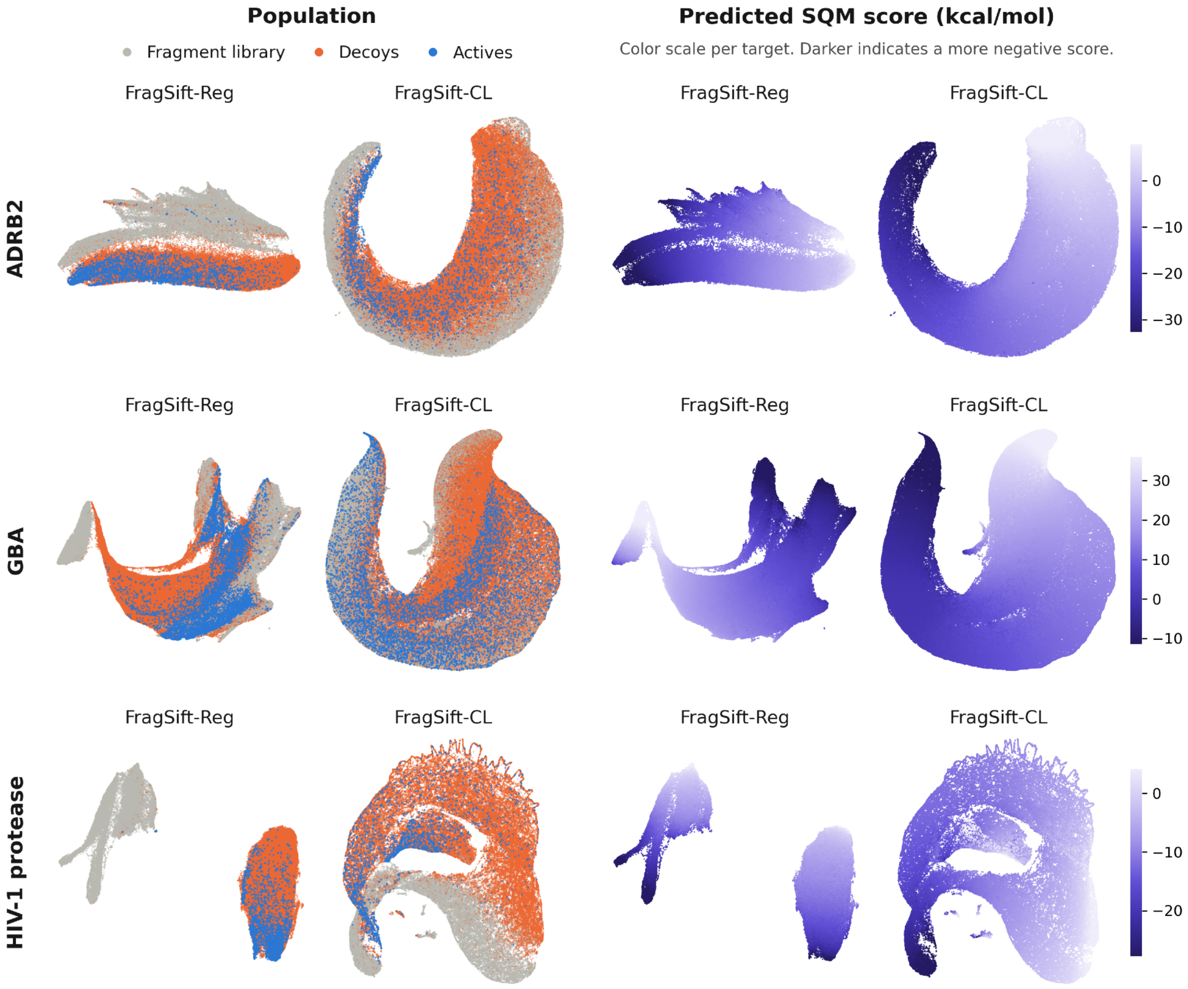


**Supplementary Figure S2. Embedding structure of the two learned models, part 1 of 2 (ADRB2, GBA, HIV-1 protease).** UMAP projections of 384-dimensional graph embeddings of MM-refined poses (15 neighbors, minimum distance 0.1, Euclidean distance, seed 42). Each row shows FragSift-Reg and FragSift-CL colored by population (left pair) or predicted SQM score (right pair). The cached projections used every third fragment and decoy pose within each input file and all active poses. The display retains fragments with at most 13 ligand heavy atoms and every third active pose, giving approximately 112,000–331,000 poses per panel across S2 and S3. Positions are retained from the full-library UMAP projections. Gray points include unlabeled fragment poses. About 49% meet the training-label requirement of a finite SQM score no greater than 100 kcal/mol. Full training sets contain 47,000–161,000 conformers per target. Score color scales span the 2nd–98th percentiles of displayed predictions pooled over both models within each row. Part 2 shows HSP90, ROCK1 and uPA.

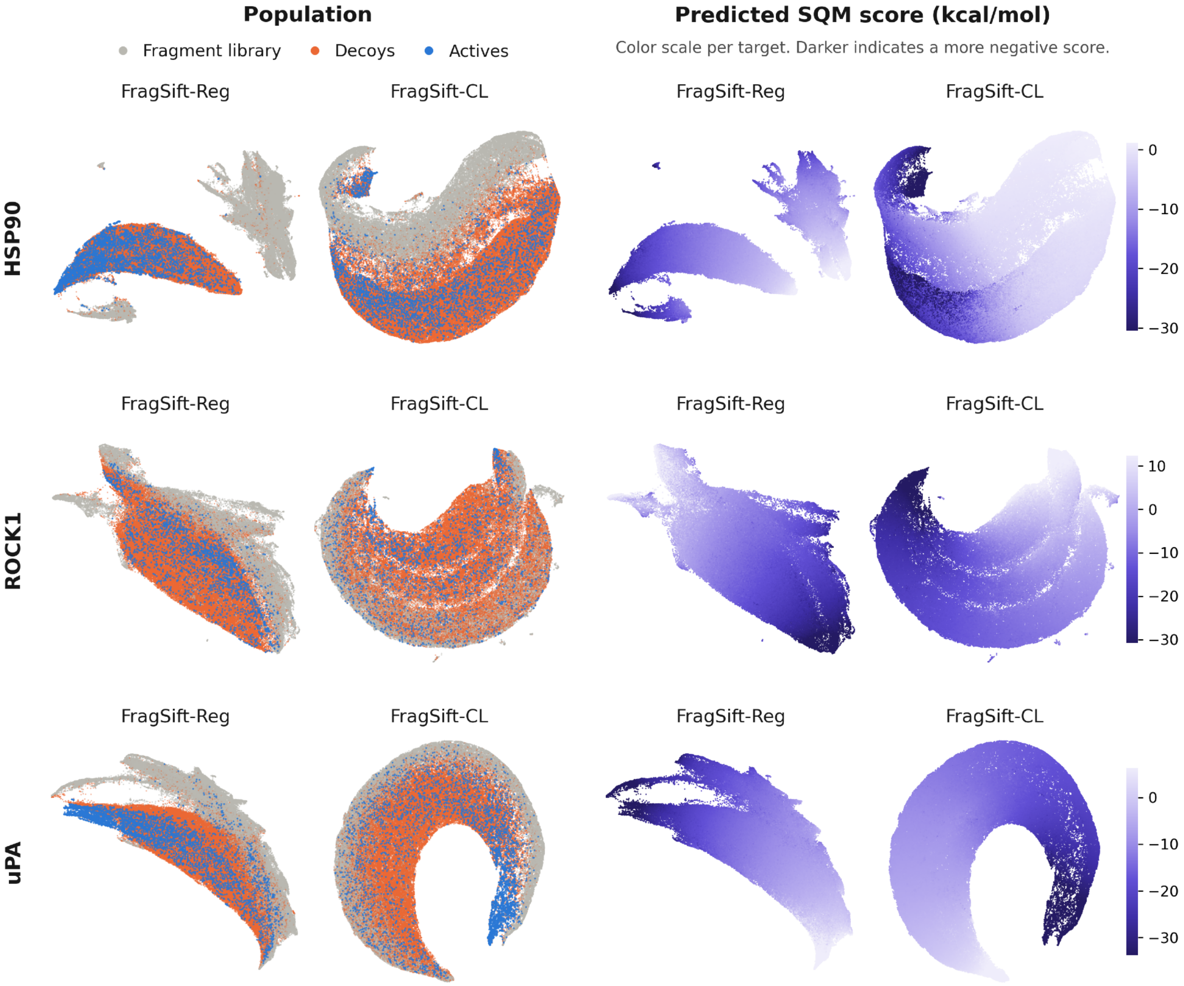



**Supplementary Figure S3. Embedding structure of the two learned models, part 2 of 2 (HSP90, ROCK1, uPA).** Panels, projection settings and color-scale convention as in Supplementary Figure S2.

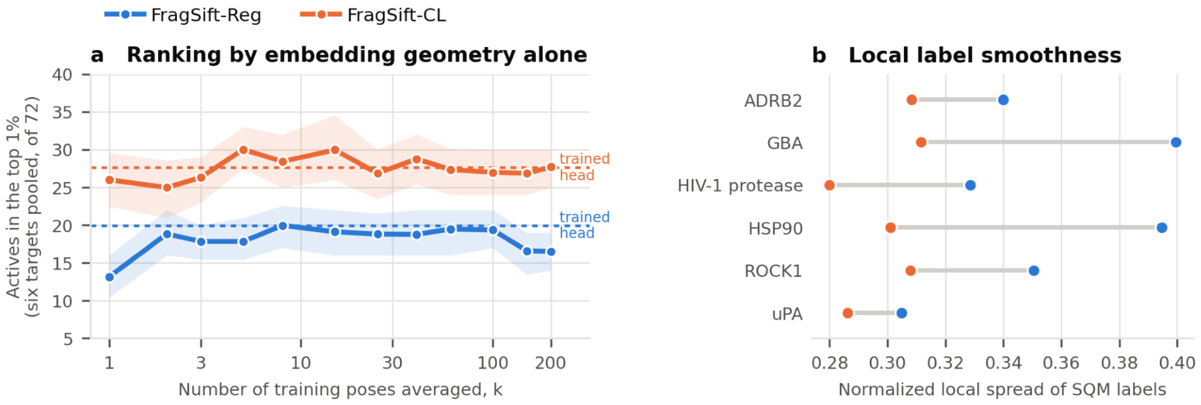


**Supplementary Figure S4. The contrastive advantage is a property of the embedding, not of the regression head.** All neighbor searches use Euclidean distance in the original 384-dimensional embeddings. (a) Each benchmark configuration receives the mean SQM label of its k nearest eligible training-fragment configurations, and each compound receives its best configuration score. Active recovery is pooled across the top twelve compounds per target, giving 72 candidate positions. Both models use matched pose subsets, with active poses randomly thinned to one third per compound to match decoy storage. Lines show means over 50 draws and bands show their 5th–95th percentiles. Dashed lines show the trained heads on the same poses, recovering approximately 28 actives for FragSift-CL and 20 for FragSift-Reg. Across tested neighborhood sizes, FragSift-CL recovers 25–30 actives and FragSift-Reg 13–20. At fifteen neighbors, the means are 29.96 and 19.12. (b) Both models use the same sample of 4,000 training poses per target. The plotted value is the median standard deviation of SQM labels among each pose's fifty nearest other training poses, divided by the standard deviation of labels in the eligible training pool. FragSift-CL has lower local spread on all six targets (mean 0.299 versus 0.353, two-sided Wilcoxon signed-rank $p = 0.031$). The screening cascade uses the trained FragSift-CL regression head.

**Supplementary Table S1.** Method-level ranking metrics on the DEKOIS 2.0 panel. ROC area under the curve (AUROC), early enrichment (EF at the top 0.5, 1, 1.5, 2, 2.5, 3, 5, and 10% of the ranked library), and BEDROC ($\alpha = 20$) for the two docking engines (PLANTS and smina), molecular mechanics (MM), semi-empirical quantum mechanics (SQM), and the learned models (Reg and CL, short for FragSift-Reg and FragSift-CL), across all six targets. Each method’s scores determine the ranking of the same 1,240-compound library per target, containing 40 known active compounds and 1,200 property-matched decoys. The learned-model rankings are evaluated without subsequent SQM rescoring or compound shortlisting. Higher values indicate better performance across all metrics.

| Target | Method | AUROC | EF at the top fraction of the ranked library (%) | | | | | | | | BEDROC ($\alpha = 20$) |
|---|---|---|---|---|---|---|---|---|---|---|---|
| | | | **0.5** | **1** | **1.5** | **2** | **2.5** | **3** | **5** | **10** | |
| ADRB2 | PLANTS | 0.660 | 10.33 | 7.75 | 6.53 | 4.96 | 4.00 | 3.35 | 2.50 | 2.25 | 0.176 |
| | smina | 0.716 | 5.17 | 2.58 | 1.63 | 2.48 | 2.00 | 1.68 | 2.00 | 2.25 | 0.152 |
| | MM | 0.748 | 10.33 | 5.17 | 3.26 | 2.48 | 2.00 | 2.51 | 1.50 | 3.50 | 0.197 |
| | Reg | 0.829 | 10.33 | 10.33 | 13.05 | 13.64 | 13.00 | 12.57 | 11.00 | 7.25 | 0.574 |
| | CL | 0.818 | 15.50 | 15.50 | 13.05 | 12.40 | 12.00 | 13.41 | 12.00 | 7.50 | 0.594 |
| | SQM | 0.702 | 20.67 | 23.25 | 21.21 | 17.36 | 17.00 | 14.24 | 9.50 | 5.50 | 0.532 |
| GBA | PLANTS | 0.494 | 5.17 | 2.58 | 1.63 | 2.48 | 3.00 | 2.51 | 1.50 | 1.25 | 0.107 |
| | smina | 0.556 | 0.00 | 0.00 | 1.63 | 1.24 | 1.00 | 0.84 | 0.50 | 1.25 | 0.070 |
| | MM | 0.762 | 0.00 | 2.58 | 1.63 | 1.24 | 1.00 | 1.68 | 2.00 | 2.00 | 0.125 |
| | Reg | 0.780 | 10.33 | 5.17 | 3.26 | 3.72 | 3.00 | 4.19 | 3.00 | 2.00 | 0.197 |
| | CL | 0.703 | 5.17 | 5.17 | 4.89 | 3.72 | 3.00 | 3.35 | 3.50 | 2.00 | 0.176 |
| | SQM | 0.672 | 5.17 | 7.75 | 6.53 | 6.20 | 6.00 | 5.86 | 3.50 | 2.00 | 0.193 |
| HIV-1 protease | PLANTS | 0.858 | 31.00 | 28.42 | 21.21 | 18.60 | 16.00 | 15.92 | 12.00 | 7.00 | 0.649 |
| | smina | 0.867 | 25.83 | 23.25 | 16.32 | 13.64 | 13.00 | 11.73 | 9.00 | 6.75 | 0.542 |
| | MM | 0.878 | 20.67 | 20.67 | 13.05 | 11.16 | 10.00 | 9.22 | 8.00 | 6.25 | 0.468 |
| | Reg | 0.863 | 15.50 | 15.50 | 14.68 | 12.40 | 11.00 | 10.05 | 9.50 | 6.00 | 0.505 |
| | CL | 0.869 | 15.50 | 15.50 | 13.05 | 11.16 | 10.00 | 10.05 | 8.00 | 6.00 | 0.463 |
| | SQM | 0.759 | 31.00 | 23.25 | 17.95 | 14.88 | 12.00 | 10.89 | 8.00 | 4.75 | 0.464 |
| HSP90 | PLANTS | 0.580 | 0.00 | 0.00 | 0.00 | 0.00 | 0.00 | 0.84 | 0.50 | 0.75 | 0.040 |
| | smina | 0.479 | 0.00 | 0.00 | 0.00 | 1.24 | 1.00 | 1.68 | 1.50 | 1.00 | 0.069 |
| | MM | 0.668 | 0.00 | 0.00 | 1.63 | 2.48 | 2.00 | 2.51 | 3.00 | 3.50 | 0.193 |
| | Reg | 0.823 | 15.50 | 12.92 | 13.05 | 11.16 | 11.00 | 11.73 | 7.50 | 4.75 | 0.436 |
| | CL | 0.716 | 15.50 | 10.33 | 8.16 | 7.44 | 7.00 | 6.70 | 5.00 | 3.50 | 0.299 |
| | SQM | 0.847 | 20.67 | 15.50 | 14.68 | 13.64 | 11.00 | 9.22 | 6.00 | 5.25 | 0.426 |
| ROCK1 | PLANTS | 0.630 | 10.33 | 5.17 | 3.26 | 2.48 | 3.00 | 2.51 | 3.00 | 2.25 | 0.169 |
| | smina | 0.602 | 0.00 | 0.00 | 0.00 | 0.00 | 0.00 | 0.00 | 1.00 | 1.75 | 0.094 |
| | MM | 0.782 | 10.33 | 7.75 | 6.53 | 6.20 | 7.00 | 5.86 | 5.50 | 4.75 | 0.348 |
| | Reg | 0.647 | 0.00 | 2.58 | 1.63 | 1.24 | 2.00 | 1.68 | 2.00 | 2.25 | 0.128 |
| | CL | 0.739 | 15.50 | 10.33 | 8.16 | 7.44 | 8.00 | 6.70 | 4.50 | 3.00 | 0.265 |
| | SQM | 0.749 | 25.83 | 12.92 | 9.79 | 7.44 | 6.00 | 5.86 | 4.50 | 3.50 | 0.291 |
| uPA | PLANTS | 0.710 | 5.17 | 10.33 | 8.16 | 9.92 | 9.00 | 8.38 | 8.00 | 5.75 | 0.418 |
| | smina | 0.640 | 0.00 | 2.58 | 1.63 | 1.24 | 1.00 | 4.19 | 5.50 | 3.75 | 0.241 |
| | MM | 0.667 | 25.83 | 18.08 | 13.05 | 11.16 | 11.00 | 11.73 | 9.00 | 5.75 | 0.480 |
| | Reg | 0.671 | 0.00 | 2.58 | 6.53 | 6.20 | 5.00 | 5.86 | 6.50 | 4.75 | 0.343 |
| | CL | 0.687 | 25.83 | 20.67 | 16.32 | 14.88 | 14.00 | 11.73 | 10.50 | 6.25 | 0.540 |
| | SQM | 0.666 | 20.67 | 15.50 | 11.42 | 8.68 | 10.00 | 10.05 | 7.50 | 5.75 | 0.428 |

**Supplementary Table S2.** Enrichment factors (EF) at the top 0.5%, 1%, 5% and 10% of the ranked library for the MM→FragSift-CL→SQM cascade (column ML) and for the same cascade with the shortlist taken from the MM score (column MM), at SQM shortlist depths of 1 to 10%. The 100% row is standalone SQM on the whole library. In both cascades the top shortlist fraction is forwarded to SQM and the other compounds score 0.0 (enrichment averaged over the orderings of tied compounds), so AUROC and BEDROC are not meaningful for the cascades and are given for the standalone methods in Supplementary Table S1. Below a 10% shortlist, EF@10% mostly counts the actives in the shortlist. SQM cost reduction is 100% minus the shortlist depth. Each target has 1,240 compounds (40 actives and 1,200 property-matched decoys). The maximum EF is 31 at 0.5% and 1%, 20 at 5% and 10 at 10%. The 3% shortlist is the recommended operating point (Fig. 4a).

| Target | SQM shortlist (%) | EF@0.5% | | EF@1% | | EF@5% | | EF@10% | | SQM reduction (%) |
| --- | --- | --- | --- | --- | --- | --- | --- | --- | --- | --- |
| | | ML | MM | ML | MM | ML | MM | ML | MM | |
| ADRB2 | 100 | 20.67 | 20.67 | 23.25 | 23.25 | 9.50 | 9.50 | 5.50 | 5.50 | – |
| | 10 | 25.83 | 20.67 | 25.83 | 12.92 | 10.00 | 4.50 | 6.80 | 2.34 | 90 |
| | 5 | 25.83 | 5.17 | 25.83 | 2.58 | 10.06 | 0.60 | 5.29 | 0.74 | 95 |
| | 3 | 25.83 | 5.17 | 23.25 | 2.58 | 7.26 | 0.93 | 3.98 | 0.93 | 97 |
| | 2.5 | 25.83 | 0.00 | 18.08 | 0.00 | 5.38 | 0.56 | 3.07 | 0.78 | 97.5 |
| | 2 | 25.83 | 0.00 | 12.92 | 0.00 | 4.06 | 0.75 | 2.42 | 0.83 | 98 |
| | 1.5 | 25.83 | 0.00 | 12.92 | 0.00 | 3.67 | 0.76 | 2.22 | 0.79 | 98.5 |
| | 1 | 20.67 | 0.00 | 10.51 | 0.21 | 2.77 | 0.78 | 1.81 | 0.82 | 99 |
| GBA | 100 | 5.17 | 5.17 | 7.75 | 7.75 | 3.50 | 3.50 | 2.00 | 2.00 | – |
| | 10 | 5.17 | 5.17 | 7.75 | 7.75 | 3.50 | 3.50 | 2.02 | 2.01 | 90 |
| | 5 | 5.17 | 5.17 | 7.75 | 2.58 | 3.53 | 2.02 | 2.18 | 1.46 | 95 |
| | 3 | 10.33 | 5.17 | 7.75 | 5.17 | 2.39 | 2.41 | 1.65 | 1.66 | 97 |
| | 2.5 | 5.17 | 5.17 | 7.75 | 2.58 | 1.95 | 1.47 | 1.49 | 1.25 | 97.5 |
| | 2 | 10.33 | 0.00 | 7.75 | 2.58 | 2.15 | 1.01 | 1.58 | 0.98 | 98 |
| | 1.5 | 15.50 | 0.00 | 7.75 | 2.58 | 2.21 | 1.24 | 1.60 | 1.11 | 98.5 |
| | 1 | 10.33 | 0.00 | 5.17 | 2.58 | 1.84 | 1.28 | 1.42 | 1.11 | 99 |
| HIV-1 protease | 100 | 31.00 | 31.00 | 23.25 | 23.25 | 8.00 | 8.00 | 4.75 | 4.75 | – |
| | 10 | 31.00 | 31.00 | 23.25 | 23.25 | 8.50 | 9.50 | 5.52 | 5.82 | 90 |
| | 5 | 25.83 | 31.00 | 18.08 | 23.25 | 7.56 | 7.09 | 4.11 | 3.81 | 95 |
| | 3 | 25.83 | 31.00 | 15.50 | 18.08 | 6.31 | 5.39 | 3.47 | 3.04 | 97 |
| | 2.5 | 25.83 | 31.00 | 15.50 | 18.08 | 5.38 | 4.87 | 3.08 | 2.85 | 97.5 |
| | 2 | 25.83 | 31.00 | 12.92 | 20.67 | 4.97 | 5.07 | 2.85 | 2.83 | 98 |
| | 1.5 | 25.83 | 31.00 | 15.50 | 20.67 | 4.09 | 4.62 | 2.43 | 2.72 | 98.5 |
| | 1 | 20.67 | 31.00 | 15.55 | 20.69 | 3.74 | 4.74 | 2.26 | 2.77 | 99 |
| HSP90 | 100 | 20.67 | 20.67 | 15.50 | 15.50 | 6.00 | 6.00 | 5.25 | 5.25 | – |
| | 10 | 25.83 | 20.67 | 15.50 | 15.50 | 6.50 | 6.50 | 3.53 | 3.52 | 90 |
| | 5 | 15.50 | 10.33 | 10.33 | 7.75 | 4.52 | 3.02 | 2.74 | 2.02 | 95 |
| | 3 | 15.50 | 10.33 | 10.33 | 5.17 | 4.37 | 1.91 | 2.58 | 1.43 | 97 |
| | 2.5 | 20.67 | 10.33 | 12.92 | 5.17 | 3.95 | 1.54 | 2.43 | 1.24 | 97.5 |
| | 2 | 15.50 | 10.33 | 10.33 | 5.17 | 3.12 | 1.75 | 1.97 | 1.33 | 98 |
| | 1.5 | 20.67 | 5.17 | 12.92 | 2.58 | 3.20 | 1.20 | 2.00 | 1.14 | 98.5 |
| | 1 | 15.50 | 0.00 | 10.33 | 0.00 | 2.84 | 0.76 | 1.89 | 0.86 | 99 |
| ROCK1 | 100 | 25.83 | 25.83 | 12.92 | 12.92 | 4.50 | 4.50 | 3.50 | 3.50 | – |
| | 10 | 20.67 | 25.83 | 12.92 | 15.50 | 4.50 | 6.00 | 2.35 | 4.57 | 90 |
| | 5 | 20.67 | 25.83 | 12.92 | 12.92 | 4.09 | 4.66 | 2.45 | 2.73 | 95 |
| | 3 | 20.67 | 25.83 | 15.50 | 12.92 | 3.87 | 2.91 | 2.38 | 1.86 | 97 |

| Target | SQM shortlist (%) | EF@0.5% | | EF@1% | | EF@5% | | EF@10% | | SQM reduction (%) |
| --- | --- | --- | --- | --- | --- | --- | --- | --- | --- | --- |
| | | **ML** | **MM** | **ML** | **MM** | **ML** | **MM** | **ML** | **MM** | |
| | 2.5 | 20.67 | 25.83 | 15.50 | 12.92 | 4.00 | 2.99 | 2.43 | 1.91 | 97.5 |
| | 2 | 15.50 | 15.50 | 10.33 | 7.75 | 2.58 | 2.17 | 1.72 | 1.54 | 98 |
| | 1.5 | 20.67 | 15.50 | 10.33 | 7.75 | 2.66 | 2.12 | 1.75 | 1.53 | 98.5 |
| | 1 | 15.50 | 10.33 | 7.93 | 5.32 | 2.23 | 1.81 | 1.57 | 1.34 | 99 |
| uPA | 100 | 20.67 | 20.67 | 15.50 | 15.50 | 7.50 | 7.50 | 5.75 | 5.75 | – |
| | 10 | 20.67 | 20.67 | 15.50 | 18.08 | 8.50 | 10.50 | 6.01 | 5.51 | 90 |
| | 5 | 20.67 | 25.83 | 15.50 | 20.67 | 10.03 | 8.53 | 5.25 | 4.58 | 95 |
| | 3 | 20.67 | 25.83 | 15.50 | 20.67 | 6.78 | 6.85 | 3.70 | 3.75 | 97 |
| | 2.5 | 20.67 | 25.83 | 18.08 | 20.67 | 6.86 | 5.33 | 3.70 | 3.02 | 97.5 |
| | 2 | 20.67 | 25.83 | 18.08 | 18.08 | 5.95 | 4.41 | 3.32 | 2.63 | 98 |
| | 1.5 | 20.67 | 25.83 | 18.08 | 15.50 | 5.08 | 4.05 | 2.92 | 2.40 | 98.5 |
| | 1 | 20.67 | 25.83 | 18.14 | 15.58 | 4.07 | 3.72 | 2.46 | 2.27 | 99 |

**Supplementary Table S3.** Per-compound resource budget by pipeline step. Compute required for a single compound to pass through each stage, in CPU core-hours for CPU stages and single-GPU hours for GPU stages. Shared stages use the same per-compound resource estimates. Both approaches include docking and MM refinement. Full-library SQM applies final SQM rescoring to all compounds. The ML-filtered cascade adds graph featurization and FragSift-CL inference, then applies SQM rescoring only to the selected compound shortlist (1–10% of the library; Supplementary Table S2). The estimated SQM cost per rescored compound is unchanged; the reduction comes from rescoring fewer compounds. At a given shortlist depth, the MM-filtered cascade has the same estimated SQM budget but omits ML graph featurization and inference. Wall-clock equivalents per compound are approximately 1 min (PLANTS), 2 min (smina), 7 min (MM), ≈18 s (FragSift-CL graph featurization, one CPU core), and ≈45 ms (FragSift-CL inference, one GCD); the 210 CPU-core-hour SQM cost corresponds to about 60 retained conformers per compound, each a MOPAC PM6-D3H4X optimization with COSMO solvation. A conformer is retained in two steps. First, poses of the same compound and protonation state that lie within 0.5 Å symmetry-corrected RMSD of each other are merged, keeping the pose with the best MM score. Second, the best 20% of the remaining poses, and at least one, are forwarded to SQM. Over the six targets this gave 58 conformers per compound on average (419,275 poses for 7,178 compounds with MM results). These screening costs exclude the one-time target-specific dataset-generation and model-training costs reported in Supplementary Table S4.

| Pipeline step | Resource | Cost per compound (h) | Compounds reaching this step | |
| --- | --- | --- | --- | --- |
| | | | **Full-library SQM** | **ML filtering + SQM** |
| PLANTS docking | CPU | 0.017 | all compounds | all compounds |
| smina docking | CPU | 0.033 | all compounds | all compounds |
| MM refinement | GPU | 0.12 | all compounds | all compounds |
| ML graph featurization | CPU | 0.005 | not used | all compounds |
| **FragSift-CL inference** | GPU | $1.3 \times 10^{-5}$ | not used | all compounds |
| **SQM rescoring** | CPU | 210 | all compounds | shortlist only (≤ 10%) |

**Supplementary Table S4. One-time computational cost of dataset generation and model training for each target.** The table reports the resources required to generate SQM-labeled fragment configurations and train the FragSift-CL scoring model. Dataset generation includes fragment docking, molecular-mechanics (MM) refinement, and semi-empirical quantum-mechanical (SQM) scoring, followed by graph construction and model training. All figures are resource estimates derived from measured per-input and per-conformer runtimes applied to the actual training dataset size per target: 1,164 distinct fragments ($\leq$ 13 heavy atoms) expanded to 1,600 protonated inputs via LigPrep, yielding a mean of 85,000 SQM-scored fragment complexes per target (range 47,000–161,000 across the six targets). CPU costs are reported in CPU core-hours and GPU costs in single-GPU hours, matching Supplementary Table S3. SQM labeling accounts for most of the CPU cost, though small fragments converge faster per conformer than drug-sized molecules. These preparation and training costs are incurred when developing a model for a target; the resulting model can then be reused to screen additional libraries against that target. The costs of screening a library with an already trained model are reported separately in Supplementary Table S3.

| Component | Cost | Comment |
| --- | --- | --- |
| Docking 1,600 protonated fragment inputs (PLANTS + smina) | 80 CPU core-h | 1,164 distinct fragments; 3 CPU core-min/input |
| MM refinement (1,600 inputs, 7 single-GPU min/input) | 187 single-GPU h | small molecules converge well |
| **SQM training data (mean 85,000 complexes; range 47,000–161,000; 40 CPU core-min/conformer)** | 56,700 CPU core-h (range 31,300–107,300) | dominant term, but small-molecule SQM converges within walltime |
| **Graph featurization of training set** | 7 CPU core-h (range 4–14) | negligible |
| ML model training | 10–15 single-GPU h | single training of a reusable model |

**Supplementary Table S5. Early enrichment in the original DEKOIS 2.0 study and the present study.** EF@0.5% is reported for six protein targets; higher values indicate better recovery of known active compounds near the top of the ranking. Each library contains 40 actives and 1,200 decoys. Evaluation uses the six highest-ranked compounds: one active among these gives EF@0.5% = 5.17, and six actives give the maximum of 31.00. The mean is calculated across the six targets. The final column counts targets for which the six highest-ranked compounds contain no known actives. Results for Glide, GOLD, and AutoDock Vina are taken from Bauer et al. (ref. 28), Supporting Information, Table S8, using default settings and placing docking failures last. Results for the other methods are from the present study (Supplementary Table S1). Each method’s own scores determine its compound ranking. The learned-model results are evaluated without subsequent SQM rescoring or compound shortlisting. Both studies use receptor structures 3NY9 for ADRB2 and 2WCG for GBA. For HIV-1 protease, HSP90, ROCK1, and uPA, respectively, the original study uses 3NU3, 1UY6, 3V8S, and 3MHW, whereas the present study uses 2AQU, 1UYG, 4W7P, and 3MWI. These historical results provide context; differences in receptor structures, preparation, and docking settings prevent a controlled comparison under identical conditions.

| Study | Method | ADRB2 | GBA | HIV-1 protease | HSP90 | ROCK1 | uPA | Mean | Targets with EF = 0 |
| --- | --- | --- | --- | --- | --- | --- | --- | --- | --- |
| DEKOIS 2.0 study | Glide | 5.17 | 0.00 | 25.83 | 5.17 | 15.50 | 31.00 | 13.78 | 1 |
| | GOLD | 5.17 | 10.33 | 25.83 | 0.00 | 0.00 | 0.00 | 6.89 | 3 |
| | AutoDock Vina | 5.17 | 0.00 | 15.50 | 0.00 | 0.00 | 0.00 | 3.44 | 4 |
| This study | PLANTS | 10.33 | 5.17 | 31.00 | 0.00 | 10.33 | 5.17 | 10.33 | 1 |
| | smina | 5.17 | 0.00 | 25.83 | 0.00 | 0.00 | 0.00 | 5.17 | 4 |
| | MM | 10.33 | 0.00 | 20.67 | 0.00 | 10.33 | 25.83 | 11.19 | 2 |
| | FragSift-Reg | 10.33 | 10.33 | 15.50 | 15.50 | 0.00 | 0.00 | 8.61 | 2 |
| | FragSift-CL | 15.50 | 5.17 | 15.50 | 15.50 | 15.50 | 25.83 | 15.50 | 0 |
| | SQM | 20.67 | 5.17 | 31.00 | 20.67 | 25.83 | 20.67 | 20.67 | 0 |

**Supplementary Table S6. Crystallographic references and binding-pose selection results, summarized by target.** The table lists the benchmark compounds, pose ensembles, and Protein Data Bank (PDB) entries included in the analysis. A pose ensemble contains the predicted binding poses for one protonation or tautomeric state of a compound. Before evaluating pose selection, we pool the poses from all states of the same compound. Each compound therefore contributes once to the reported statistics. “Own” references contain the benchmark compound itself in the crystallographic structure. “Analog” references contain a closely related molecule. An analog was accepted only if the largest shared molecular substructure covered at least 95% of the smaller molecule and the Morgan-fingerprint Tanimoto similarity was at least 0.50 (radius 2, 2,048 bits). For these analog references, pose agreement was evaluated only over the shared molecular substructure. “Resolution” reports the resolution of the crystallographic structures. “Cα fit” measures how closely the protein structure used for docking matches the crystallographic protein structure after alignment, using RMSD between their Cα backbone atoms. Ranges are shown when multiple reference structures are used. For each compound, we select the five highest-ranked poses under MM and, separately, under SQM. Within each set, we identify the pose with the lowest RMSD to the crystallographic reference. RMSD is calculated from heavy-atom positions in the common coordinate frame established by protein alignment, accounting for molecular symmetry. The MM and SQM columns report the median of these per-compound minimum RMSDs; lower values indicate better agreement with the reference. “SQM / MM closer” gives the number of compounds for which SQM or MM, respectively, achieved the lower minimum RMSD. Per-compound reference identifiers, similarity values, and RMSDs will be provided in the Zenodo deposit (pose_selection_references.csv; see Data availability).

| Target | Compounds | Pose ensembles | PDB entries | Own / analog | Resolution (Å) | Cα fit (Å) | Median min. RMSD (Å) | | SQM / MM closer |
| --- | --- | --- | --- | --- | --- | --- | --- | --- | --- |
| | | | | | | | **MM score** | **SQM score** | |
| ADRB2 | 1 | 1 | 1 | 1 / 0 | 2.60 | 0.36 | 0.88 | 0.89 | 0 / 1 |
| GBA | 1 | 1 | 1 | 1 / 0 | 2.11 | 0.31 | 1.90 | 0.71 | 1 / 0 |
| HIV-1 protease | 10 | 12 | 8 | 2 / 8 | 1.02–2.10 | 0.32–0.71 | 1.03 | 1.05 | 8 / 2 |
| HSP90 | 22 | 37 | 16 | 14 / 8 | 1.44–2.70 | 0.21–0.89 | 3.25 | 1.55 | 16 / 6 |
| ROCK1 | 4 | 4 | 3 | 4 / 0 | 2.60–3.30 | 2.19–2.23 | 1.81 | 1.64 | 2 / 2 |
| uPA | 2 | 3 | 2 | 1 / 1 | 2.20–2.60 | 0.33–1.32 | 2.80 | 1.25 | 2 / 0 |
| **All** | **40** | **58** | **31** | **23 / 17** | **1.02–3.30** | **0.21–2.23** | **1.81** | **1.40** | **29 / 11** |

**Supplementary Table S7. Agreement of MM and learned-model benchmark compound rankings with SQM.** For each protein target, the table reports the Spearman rank correlation between the compound ranking produced by MM, FragSift-Reg, or FragSift-CL and the reference ranking produced by SQM. Values closer to 1 indicate closer agreement with the SQM ranking. To construct each ranking, a method assigns every compound its lowest, most favorable score across the included poses and protonation states. Compounds are then ordered by these scores. The best-scoring pose is selected independently for each method: MM may favor one configuration of a compound, while a learned model or SQM favors another. The correlation therefore measures agreement in the ordering of compounds, without requiring the methods to select the same configuration for each compound. All comparisons use the same set of poses with finite SQM labels of at most 100 kcal/mol. These correlations are calculated before applying the additional strain-based pose filter used in the screening pipeline. Please note that Spearman correlation measures agreement across the full compound ranking and does not specifically assess recovery at its highest-ranked end. The screening objective (recovering known active compounds among the highest-ranked candidates) is evaluated separately through early enrichment (Fig. 2 and Supplementary Table S1).

| Target | MM | FragSift-Reg | FragSift-CL |
| --- | --- | --- | --- |
| ADRB2 | 0.600 | 0.666 | 0.658 |
| GBA | 0.370 | 0.591 | 0.613 |
| HIV-1 protease | 0.515 | 0.509 | 0.556 |
| HSP90 | 0.333 | 0.554 | 0.453 |
| ROCK1 | 0.501 | 0.618 | 0.667 |
| uPA | 0.686 | 0.783 | 0.799 |

**Supplementary Table S8. Agreement with SQM when ranking poses within each compound.** This analysis tests whether the learned scoring models order alternative configurations of the same compound similarly to SQM. For each compound in the DEKOIS benchmark libraries, a separate Spearman correlation, $\rho$, is calculated between the model predictions and reference SQM scores across its labeled poses and protonation states. These correlations are calculated before applying the additional strain-based pose filter used in the screening pipeline. Compounds are included when they have at least three labeled poses and both predicted and reference scores vary across those poses. The first two numerical columns report the median correlation across eligible compounds for each target; each compound contributes one correlation. Higher values indicate closer agreement with SQM. The last two columns report the percentage of compounds with a nonpositive correlation ($\rho \leq 0$). Across the six libraries, this occurs in 367 of 7,159 compound-level correlations (5.1%) for FragSift-Reg and 222 of 7,159 (3.1%) for FragSift-CL. FragSift-CL has a higher median correlation on all six targets and a lower percentage of nonpositive correlations on five; ADRB2 is the exception.

| Target | Median $\rho$: FragSift-Reg | Median $\rho$: FragSift-CL | $\rho \leq 0$: FragSift-Reg | $\rho \leq 0$: FragSift-CL |
| --- | --- | --- | --- | --- |
| ADRB2 | 0.604 | 0.607 | 0.8% | 1.0% |
| GBA | 0.440 | 0.469 | 5.5% | 2.8% |
| HIV-1 protease | 0.268 | 0.377 | 14% | 7.7% |
| HSP90 | 0.485 | 0.514 | 4.4% | 2.5% |
| ROCK1 | 0.562 | 0.571 | 3.3% | 2.6% |
| uPA | 0.510 | 0.515 | 2.4% | 1.9% |

**Supplementary Table S9. Neighborhood composition around benchmark poses.** For each target and model, 2,000 MM-refined DEKOIS active and decoy configurations were sampled without replacement. The neighbor pool included all cached fragment and benchmark poses. The table gives the percentage of queries with a nearest neighbor from the same parent compound, and the mean percentages of same-parent configurations among the ten nearest neighbors and of training-fragment configurations among the fifteen nearest neighbors. Euclidean distances were calculated in the original 384-dimensional embeddings, excluding each query from its own neighborhood. Same compound groups configurations across protonation states. Training-fragment neighbors have at most 13 ligand heavy atoms and a finite SQM label no greater than 100 kcal/mol.

| Target | FragSift-Reg: Same compound 1NN (%) | FragSift-CL: Same compound 1NN (%) | FragSift-Reg: Same compound share of 10NN (%) | FragSift-CL: Same compound share of 10NN (%) | FragSift-Reg: fragment share of 15NN (%) | FragSift-CL: fragment share of 15NN (%) |
| --- | --- | --- | --- | --- | --- | --- |
| ADRB2 | 33.30 | 4.75 | 13.74 | 2.93 | 0.44 | 3.44 |
| GBA | 40.75 | 2.15 | 19.56 | 1.58 | 2.08 | 7.86 |
| HIV-1 protease | 34.75 | 2.15 | 17.88 | 1.86 | 0.06 | 1.59 |
| HSP90 | 44.05 | 5.00 | 20.06 | 3.14 | 0.11 | 0.89 |
| ROCK1 | 47.25 | 10.05 | 20.37 | 4.52 | 1.29 | 5.10 |
| uPA | 37.10 | 4.50 | 17.04 | 3.01 | 1.07 | 3.10 |

**Supplementary Table S10. Software versions and computational environments.** Summary of third-party software packages, versions, and computational environments used across the physics-based data-generation and screening pipeline and the machine-learning training and inference workflows. Physics pipeline stages were executed across two conda environments (MM environment for docking and molecular-mechanics refinement; SQM environment for semi-empirical quantum-mechanical optimization and scoring). Machine-learning models were trained and evaluated on LUMI-G nodes (eight AMD MI250X graphics compute dies).

| Stage | Software / package | Version | Role |
| --- | --- | --- | --- |
| Structure preparation | Schrödinger Suite (Maestro, LigPrep, Protein Preparation Wizard, Epik, PROPKA3) | Release 2024-4 (Build 118; Maestro 14.2, Epik 7.0) | Ligand protonation/tautomer enumeration and receptor preparation |
| Conformer generation | CDPKit (CONFORGE) | 1.2.3 | Ligand 3D conformer generation (docking, MM, SQM) |
| Molecular docking | PLANTS | 1.2 | Ensemble docking (ChemPLP scoring) |
| Molecular docking | smina | 2017.11.9 (AutoDock Vina 1.1.2 fork) | Ensemble docking (Vina scoring) |
| MM refinement and scoring | OpenMM | 8.1.1 | Energy minimization, Langevin annealing, and OBC2 implicit-solvent scoring |
| Parameterization | AmberTools (Antechamber, tleap, ParmEd) | 22.5 (MM stage); 23.6 (SQM stage) | GAFF2/AM1-BCC ligand parameterization and ff14SB protein topology |
| SQM optimization and scoring | MOPAC | 23.1.2 (SQM stage); 22.1.1 (MM env) | PM6-D3H4X/COSMO geometry optimization and single-point scoring |
| Format conversion and chemistry | Open Babel | 3.1.1 | Format conversion, bond-order parsing (SETPI), formal charge assignment |
| Cheminformatics | RDKit | 2023.03.3 (MM stage); 2024.03.6 (SQM stage) | Graph featurization, Tanimoto/MCS calculations, substructure matching |
| Symmetry-corrected RMSD | spyrmsd | 0.8.0 | Symmetry-aware heavy-atom RMSD filtering and pose evaluation |
| Workflow orchestration | HyperQueue | 0.24.0 | High-throughput Slurm task scheduling on HPC clusters |
| Core runtime (physics) | Python | 3.9.19 (MM stage); 3.9.20 (SQM stage) | Physics pipeline execution environments |
| ML training and inference | PyTorch / PyTorch Geometric / PyTorch Lightning | 2.0.1 (ROCm 5.4.2) / 2.3.0 / 2.2.0 | GNN training and inference on LUMI-G (AMD MI250X) |
| Pretrained embeddings | ESM-2 / Ankh / ChemBERTa-2 | facebook/esm2_t6_8M_UR50D; ElnaggarLab/ankh-base (ankh 1.10.0); DeepChem/ChemBERTa-77M-MLM | Residue-level protein and molecule-level ligand embeddings (refs. 74–76) |

### Supplementary Note 1. Model training technical details

To evaluate transfer from fragment-derived SQM supervision to larger molecules, we trained two target-specific scoring models using the same graph neural network architecture[9] and fragment training data. FragSift-Reg was trained end-to-end from random initialization to predict SQM scores. FragSift-CL used contrastive pretraining[27] to organize the graph representations according to SQM-score similarity, followed by regression-head training with the encoder weights held fixed. Both models take an MM-refined protein–molecule configuration as input and predict the SQM score of its corresponding optimized complex. Graph nodes represent ligand heavy atoms and binding-site protein residues. The encoder first maps each node's features through a two-layer MLP ($1,148 \rightarrow 256 \rightarrow 64$). Two message-passing blocks follow. Each block updates the edge features with an MLP, the node features with four-head GATv2 attention, and a 384-dimensional global state. The global state is initialized from a ligand embedding and updated from the sum-pooled node features. Batch normalization, synchronized across GPUs, follows the first block. The regression head maps the 384-dimensional graph embedding to the score through one hidden layer ($384 \rightarrow 64 \rightarrow 1$, ReLU). The encoder has 1,007,424 parameters and the head 24,705.

Each target had one training set and one validation set. Conformations with a non-finite SQM score or a score above 100 kcal/mol were removed from both sets. The training set contained only fragments with at most 13 heavy atoms (Methods, "Generation of SQM-labeled fragment datasets"). For each target, contrastive pretraining and regression training used the same fragment training set and the same separate validation set of drug-sized molecules. During contrastive pretraining, the validation set was used only to monitor the loss; it did not contribute to parameter updates, early stopping, or encoder selection. Contrastive pretraining therefore required no additional training data.

Contrastive pretraining encourages configurations with smaller SQM-score differences from an anchor to have more similar representations than configurations with larger score differences. We applied the contrastive objective to the 384-dimensional graph embedding. The label distance was the absolute difference between SQM scores, the feature similarity was the negative Euclidean distance between embeddings, and the temperature was $\tau = 2.0$. Encoders were trained for a fixed 400 epochs with AdamW (learning rate $1 \times 10^{-3}$, weight decay $1 \times 10^{-5}$, $\beta_1 = 0.9$, $\beta_2 = 0.999$, $\varepsilon = 1 \times 10^{-8}$). The learning rate followed a cosine-annealing schedule updated once per epoch ($T_{max} = 400$ epochs, minimum learning rate $1 \times 10^{-6}$, no warm-up). Batches held 256 complexes per GPU (2,048 across eight GPUs). The RNC loss was computed within each per-GPU batch, so each sample was ranked against at most 255 others. Dropout was 0.3 after the node-feature MLP and on the graph embedding, and 0 inside the message-passing layers. No gradient clipping was used. The validation RNC loss was logged but used neither for early stopping nor for model selection: the encoder from the final (400th) epoch was carried forward to the supervised stage.

FragSift-Reg and FragSift-CL then followed the same supervised protocol and differed only in initialization and in which parameters were updated. FragSift-Reg started from random weights and updated all 1,032,129 parameters. FragSift-CL loaded its pretrained encoder, froze all encoder weights and updated only the 24,705 head parameters. Although the encoder weights were held fixed, the encoder remained in training mode: dropout stayed active, and batch-normalization running statistics continued to update. The loss was the root mean square error (RMSE) between predicted and SQM scores; no RNC term was used at this stage. Both models used AdamW with the same settings as in pretraining (learning rate $1 \times 10^{-3}$, weight decay $1 \times 10^{-5}$, $\beta_1 = 0.9$, $\beta_2 = 0.999$), 128 complexes per GPU (1,024 across eight GPUs), gradient clipping at a global L2 norm of 0.5, and dropout of 0.3 (also inside the regression head). The learning rate followed a per-epoch cosine decay over a maximum budget of 1,000 epochs without warm-up, $lr(t) = 1 \times 10^{-3} \cdot ½[1 + \cos(\pi t/1000)]$. After every epoch we computed the Spearman correlation between predicted and SQM scores on the validation set, on each of the eight data-parallel shards, and averaged the eight values. Training stopped once this correlation had not improved for 150 consecutive epochs, and the checkpoint with the highest value became the final model. In practice training ended after roughly 150–450 epochs.

All models were trained on one LUMI-G node (eight AMD MI250X graphics compute dies) using distributed data parallelism in 32-bit floating point, with PyTorch 2.0.1 (ROCm 5.4.2), PyTorch Geometric 2.3.0 and PyTorch Lightning 2.2.0. Random seeds were set with PyTorch Lightning's seed_everything: 42 for pretraining, where deterministic algorithms were also requested where available, and 0 for regression training. GPU kernels were not forced to be deterministic during regression training, so repeated runs can differ slightly.
